# CXCR3 modulation enables tissue-selective CD8⁺ T-cell immunity driven by oxygenation

**DOI:** 10.64898/2026.12.09.772334

**Authors:** Yin Sun, Maria Rosaria Vitale, Min Kyung Lee, Sijie Chen, Wenjuan Zhu, Noah S. Wagner, Tanvi Shankar, Nianping Liu, Renjie Shang, Di Yin, Yuhsin Vivian Huang, Hiranya Amritavalli Sundar, Lu Liu, Lichao Liu, Xiaochun Yang, Xiaojie Qiu, Joel W. Neal, Ronald M. Witteles, Mark Mercola, Kory J. Lavine, Gerald J. Berry, Edward E. Graves, Pilar Alcaide, Mengcheng Shen, Anja Karlstaedt, Han Zhu

## Abstract

Understanding how local environments shape CD8⁺ T-cell responses to targeting the same immune receptor may offer strategies for tissue-specific CD8⁺ T-cell immunomodulation. In our melanoma-bearing model of immune checkpoint inhibitor–associated myocarditis, CXCR3 blockade suppressed pathogenic cardiac while enhancing therapeutic tumor CD8⁺ T-cell cytotoxicity. We identified oxygen availability as an environmental determinant that rewired CXCR3 signaling in CD8⁺ T cells: CXCR3 inhibition suppressed mTORC1–MYC-dependent glycolysis and effector function under relatively oxygenated conditions, but enhanced HIF1α-dependent glycolysis and effector function under relatively oxygen-restricted conditions despite mTORC1–MYC suppression. Altering oxygen availability reversed functional responses in heart- and tumor-derived CD8⁺ T cells independent of tissue origin, and this oxygen-dependent regulation was conserved in human CD8⁺ T cells. Thus, oxygenation shapes the tissue-specific functional consequences of CXCR3 perturbation.

## Main Text

Achieving tissue-specific biological effects remains a major challenge in immunomodulation (*1*, *2*). This problem is particularly relevant during immune checkpoint blockade, in which activated CD8⁺ T cells can simultaneously promote antitumor immunity and cause inflammatory injury in healthy tissues (*3–5*). Immune checkpoint inhibitor–associated myocarditis (ICIM), a severe and potentially fatal immune-related adverse event (irAE) in the heart, exemplifies this challenge (*6–9*). Current treatment for ICIM relies primarily on broad immunosuppression, which can compromise antitumor immunity (*10*, *11*), highlighting the need for strategies that selectively restrain pathogenic immune responses while preserving therapeutic immunity.

C-X-C motif chemokine receptor 3 (CXCR3) is a chemokine receptor expressed by activated CD8⁺ T cells that, together with its ligands CXCL9, CXCL10, and CXCL11, regulates T cell trafficking and effector responses during inflammation and cancer (*12–14*). In the heart, accumulation of CXCR3⁺ effector CD8⁺ T cells is causal for ICIM, and blockade of the CXCL9/10–CXCR3 axis attenuates myocardial inflammation (*11*, *15*, *16*). In tumors, however, CXCR3 has been reported to play both pro- and anti-tumor roles (*17–23*). These tissue-specific observations make CXCR3 a compelling immune receptor for investigating how tissue environments shape CD8⁺ T-cell responses. Defining this environmental regulation may provide a basis for tissue-specific immunomodulation, yet the signals that govern CXCR3-dependent responses across tissues remain unclear.

## Results

### Establishment of a melanoma-bearing ICIM model with CXCR3⁺ CD8⁺ T-cell accumulation in heart and tumor

To investigate CXCR3-dependent CD8⁺ T cell responses across distinct tissue environments, we sought to establish a model in which cardiac inflammation and antitumor immunity could be examined concurrently during checkpoint blockade. We used B16F1 melanoma-bearing C57BL/6J mice (*24–26*), and tested whether combined anti–PD-1 and anti–CTLA-4 blockade (ICI treatment) could induce myocarditis in this tumor-bearing setting. We therefore longitudinally assessed cardiac injury and tumor growth at baseline and after one and two weeks of treatment (**fig. S1A**).

Compared with IgG-treated controls, ICI treatment progressively increased serum cardiac troponin I (cTnI), which was significantly elevated by two weeks (**fig. S1B**), while simultaneously suppressing tumor growth (**fig. S1C**). Event-free survival declined during ICI treatment, whereas all IgG-treated animals remained myocarditis-free and survived throughout the study (**fig. S1D**). To determine whether the elevation of serum cTnI reflected bona fide myocardial injury, we next performed histopathological analyses. Hematoxylin and eosin (H&E) staining revealed minimal myocardial inflammation at baseline, followed by progressive leukocyte infiltration after one week of ICI treatment and extensive myocarditis by two weeks (**fig. S1**, **E** and **F**). Consistent with these pathological findings, immunofluorescence staining demonstrated a marked increase in cleaved caspase-3 (CC3)-positive cardiomyocytes overtime, indicating progressive cardiomyocyte apoptosis during disease development (**fig. S1**, **G** and **H**). We next examined CD8⁺ T-cells dynamics during disease progression. Flow cytometric profiling demonstrated progressive accumulation of CD8⁺ T cells in both cardiac and tumor tissues during ICI treatment (**fig. S2**, **A** to **D**). Notably, CXCR3⁺ CD8⁺ T cells expanded in parallel with myocarditis progression and antitumor activity, peaking in both organs by the week two. Collectively, we established a melanoma-bearing ICIM model and identified CXCR3⁺ CD8⁺ T cells as an immune population associated with both cardiac toxicity and antitumor immunity. We therefore asked what the consequences of perturbing CXCR3 during ICI treatment would be for the heart and tumors.

### CXCR3 perturbation reveals context-dependent CD8⁺ T cell responses

While our previous studies identified a cardiopathogenic role for CXCR3 in a tumor-free MRL model of ICIM (*16*), we first asked whether this phenotype was conserved in the C57BL/6J background required for the syngeneic B16F1 melanoma model. We therefore induced ICIM in tumor-free wild-type (WT) and *Cxcr3^-/-^* C57BL/6J mice (**Fig. 1, A** and **B**). Compared with WT mice, *Cxcr3* deficiency markedly reduced myocardial inflammation, cardiomyocyte apoptosis, and serum cTnI (**Fig. 1, C** to **F**), confirming a conserved cardiopathogenic role for CXCR3 in this background. We then examined the consequences of *Cxcr3* deficiency in melanoma-bearing ICIM mice (**Fig. 1G**). All *Cxcr3^-/-^* mice survived until the study endpoint (**Fig. 1H**). Unexpectedly, rather than impairing antitumor immunity, *Cxcr3* deficiency significantly suppressed tumor weight and growth compared with WT controls (**Fig. 1, I** and **J**), suggesting that the cardioprotective effect of *Cxcr3* deficiency may not necessarily come at the expense of tumor immunity. To determine whether improved tumor control was associated with enhanced CD8⁺ T-cell function in *Cxcr3^-/-^* mice, we analyzed effector molecule expression in tumor-infiltrating CD8⁺ T cells of both genotypes. *Cxcr3* deficiency increased the frequencies of IFNγ⁺, GZMB⁺, and PRF1⁺ CD8⁺ T cells within tumors (**Fig. 1K**), indicating enhanced cytotoxic and effector activity. In contrast, cardiac CD8⁺ T cells from *Cxcr3^-/-^* mice displayed significantly reduced frequencies of IFNγ⁺, GZMB⁺, and PRF1⁺ cells compared to those of WT mice (**Fig. 1L**), indicating diminished inflammatory effector function. Collectively, these findings demonstrate that *Cxcr3* deficiency produces divergent CD8⁺ T cell responses across cardiac and tumor tissues, suppressing inflammatory effector function in the heart while enhancing antitumor effector function in the tumor.

**Fig. 1.**
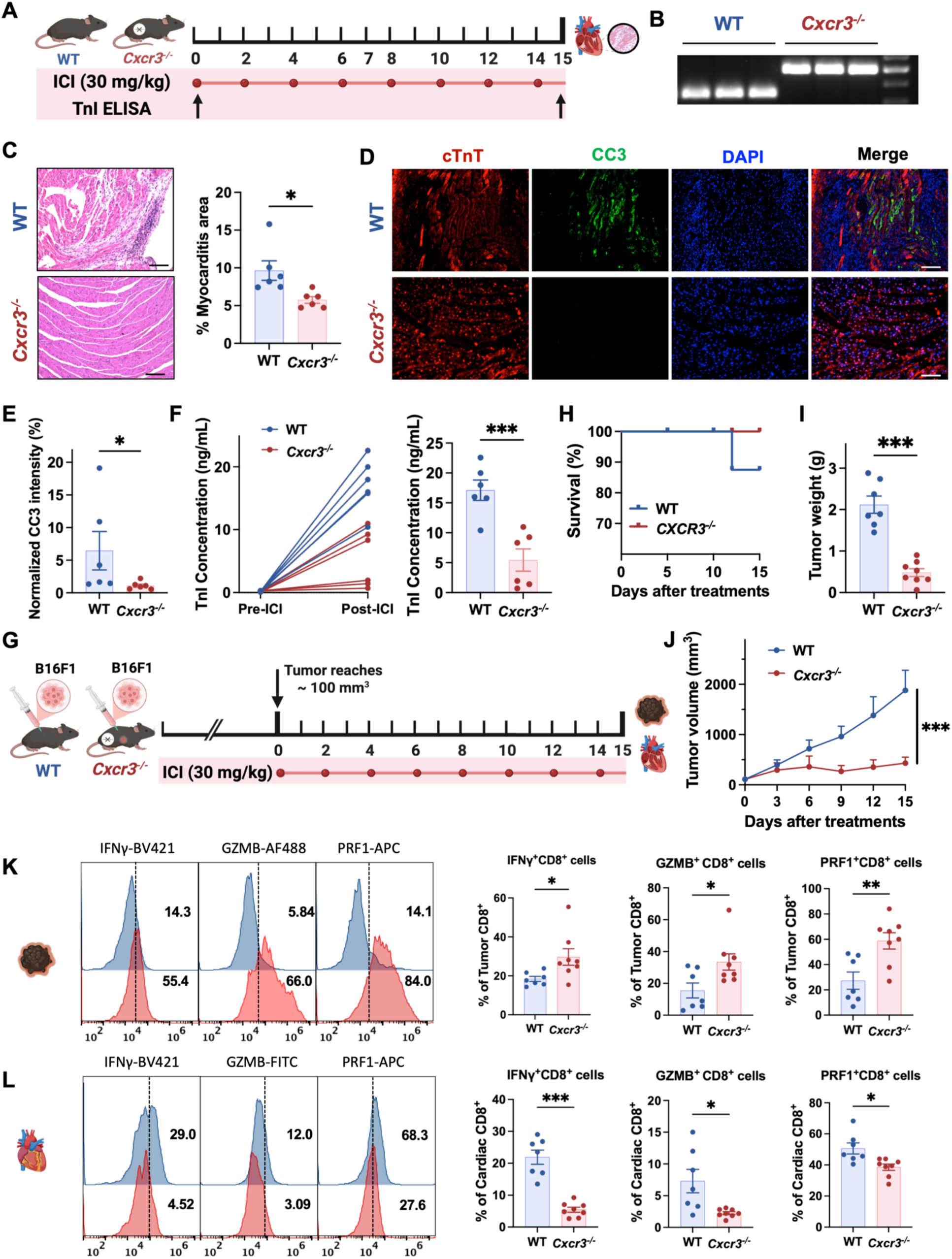
*Cxcr3* deficiency suppresses ICI-induced myocarditis and enhances antitumor immunity. **(A)** Experimental design of the ICI-induced myocarditis model in wild-type (WT) and *Cxcr3^-/-^* C57BL/6J mice (n = 6 mice per group). Mice were treated with ICIs for 2 weeks, with serum cTnI measured at the indicated time points and cardiac tissues collected at the endpoint. Colored dots indicate individual ICI administrations; arrows indicate blood collection for serum cTnI measurement. **(B)** Genotyping PCR confirming *Cxcr3* deletion. **(C)** Representative hematoxylin and eosin (H&E)-stained cardiac sections (left) and quantification of myocarditis area (right) in WT and *Cxcr3^-/-^* mice after ICI treatment. Scale bars, 100 *μ*m. **(D)** Representative immunofluorescence images of cardiac sections stained for cardiac troponin T (cTnT, red), cleaved caspase-3 (CC3, green), and DAPI (blue) in WT and *Cxcr3^-/-^* mice after ICI treatment. Scale bars, 100 *μ*m. (**E**) Quantification of CC3 intensity in cardiomyocytes normalized to the corresponding cardiomyocyte signal. (**F**) Longitudinal serum cardiac troponin I (cTnI) concentrations in individual WT and *Cxcr3^-/-^* mice (left) and endpoint serum cTnI concentrations (right). (**G**) Experimental design of the B16F1 melanoma-bearing ICI myocarditis model in WT and *Cxcr3^-/-^* mice (n = 8 mice per group). Mice bearing subcutaneous B16F1 melanomas were treated with ICIs for 2 weeks and tumors and hearts were collected at the endpoint. Colored dots indicate individual ICI administrations. (**H**) Survival of WT and *Cxcr3^-/-^* mice during ICI treatment. (**I**) Tumor weights in WT and *Cxcr3^-/-^* mice at the endpoint. (**J**) Tumor growth in WT and *Cxcr3^-/-^* mice during ICI treatment. (**K** and **L**) Representative flow cytometry histograms (left) and quantification (right) of IFNγ⁺, granzyme B (GZMB)⁺, and perforin-1 (PRF1)⁺ cells among cardiac or tumor-infiltrating CD8⁺ T cells from WT and *Cxcr3^-/-^* mice. Numbers indicate the percentages of cells within the indicated gates. Data are presented as mean ± SEM. Statistical significance was determined using two-tailed unpaired Welch’s t-tests (C, F, I-L) or a two-tailed Mann-Whitney test (E). \**P* < 0.05, \*\**P* < 0.01, \*\*\**P* < 0.001.

We next asked whether these opposing responses were intrinsic to CD8⁺ T cells or depended on their tissue environments. We examined the direct effects of genetic and pharmacologic CXCR3 perturbation on CD8⁺ T-cell effector function *in vitro*. For pharmacologic perturbation, we used ACT-777991, a potent and selective small-molecule CXCR3 antagonist that has undergone phase 1 clinical evaluation (**Fig. 2A**) (*27*, *28*). ACT-777991 inhibited CXCL10-induced CXCR3 receptor internalization in CD8⁺ T cells, with an IC_50_ of 38.3 nM (**Fig. 2B**). We first examined cardiac cytotoxicity using an *in vitro* coculture system of neonatal mouse cardiomyocytes and activated CD8⁺ T cells (**Fig. 2C**). WT CD8⁺ T cells induced substantial cardiomyocyte apoptosis, whereas *Cxcr3^-/-^* CD8⁺ T cells exhibited significantly reduced cytotoxicity. Treatment of WT CD8⁺ T cells with ACT-777991 similarly reduced cardiomyocyte apoptosis, partially phenocopying genetic *Cxcr3* deletion (**Fig. 2D**). To determine whether this cardioprotective effect was conserved in human cells, we next established a complementary co-culture system using human iPSC-derived cardiomyocytes (iPSC-CMs) and activated human WT or *CXCR3*-deficient (generated by lentiviral CRISPR-mediated gene disruption) CD8⁺ T cells (**Fig. 2, E** and **F**). Consistent with the mouse cells, both CRISPR/Cas9-mediated *CXCR3* deletion and ACT-777991 treatment significantly reduced CD8⁺ T cell-induced iPSC-CM apoptosis (**Fig. 2, G** and **H**). Together, these results demonstrate that genetic or pharmacologic CXCR3 perturbation consistently attenuates CD8⁺ T cell-mediated cardiotoxicity across mouse and human systems.

**Fig. 2.**
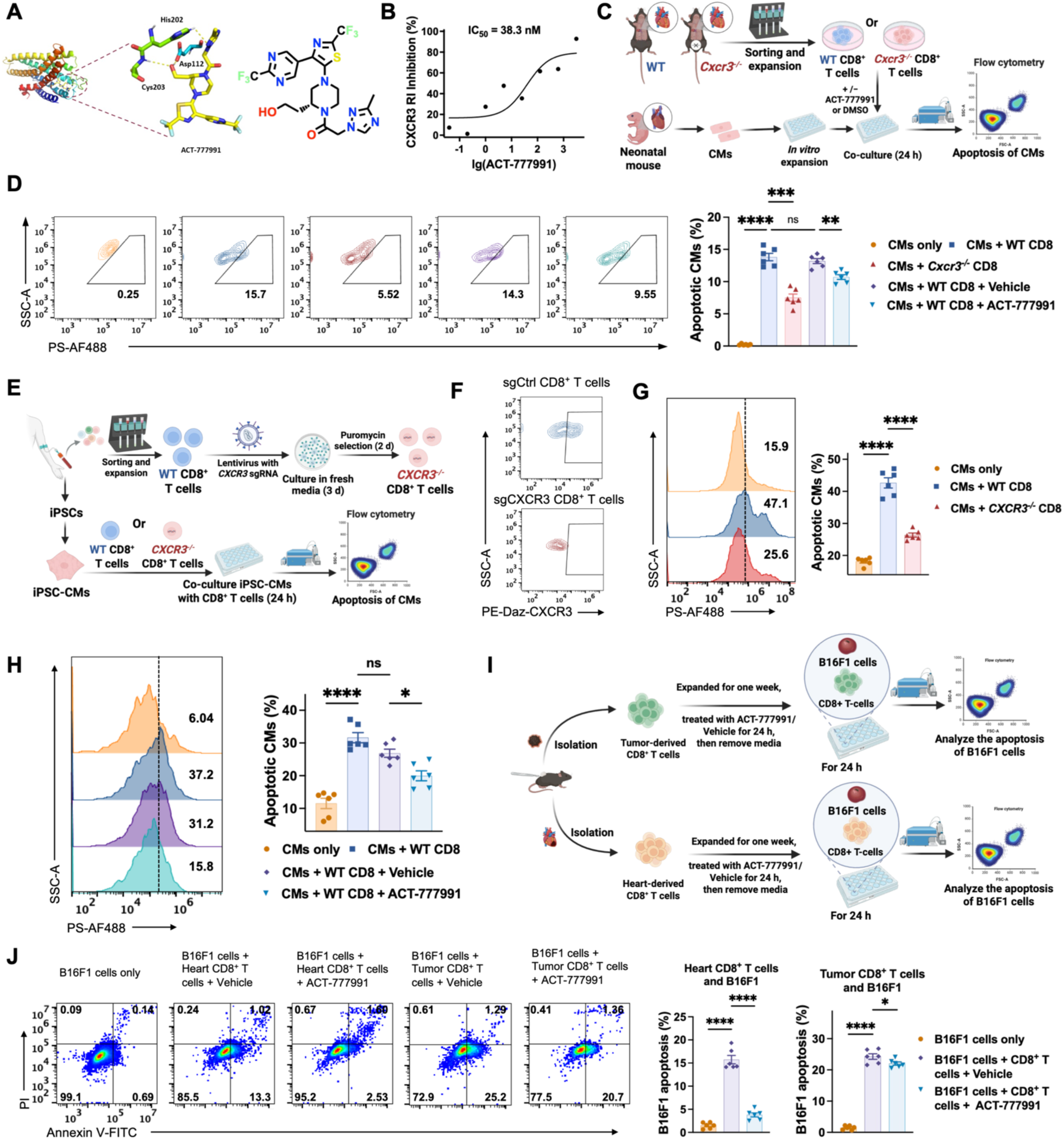
CXCR3 loss or pharmacologic inhibition reduces CD8⁺ T cell-mediated cardiomyocyte injury and tumor cell killing *in vitro*. (**A**) Predicted binding mode and chemical structure of the CXCR3 antagonist ACT-777991. (**B**) CXCR3 internalization assay showing dose-dependent inhibition of CXCL10-induced CXCR3 internalization by ACT-777991. Data represent the mean of two independent experiments. The IC_50_ value was determined by nonlinear regression using a three-parameter logistic model. (**C**) Experimental design of neonatal mouse CM and CD8⁺ T cell co-culture assays. WT or *Cxcr3^-/-^* CD8⁺ T cells were co-cultured with neonatal mouse CMs for 24 h. For pharmacologic inhibition, WT CD8⁺ T cells were co-cultured with CMs in the presence of vehicle or ACT-777991. CM apoptosis was assessed by flow cytometry. (**D**) Representative flow cytometry plots (left) and quantification (right) of apoptotic neonatal mouse CMs cultured alone or co-cultured with WT, *Cxcr3^-/-^*, vehicle-treated WT, or ACT-777991-treated WT CD8⁺ T cells. Numbers indicate the percentages of cells within the indicated gates. (**E**) Experimental design of human iPSC-CM and CD8⁺ T cell co-culture assays. *CXCR3*-deficient CD8⁺ T cells were generated by lentiviral delivery of *CXCR3*-targeting sgRNA followed by puromycin selection. WT or *CXCR3*-deficient CD8⁺ T cells were co-cultured with iPSC-CMs for 24 h, followed by flow cytometric analysis of CM apoptosis. (**F**) Representative flow cytometry plots showing CXCR3 expression in control sgRNA- and CXCR3-targeting sgRNA-transduced CD8⁺ T cells. (**G**) Representative flow cytometry histograms (left) and quantification (right) of apoptotic iPSC-CMs cultured alone or co-cultured with WT or *CXCR3*-deficient CD8⁺ T cells. Numbers indicate the percentages of cells within the indicated gates. (**H**) Representative flow cytometry histograms (left) and quantification (right) of apoptotic iPSC-CMs cultured alone or co-cultured with WT CD8⁺ T cells treated with vehicle or ACT-777991. Numbers indicate the percentages of cells within the indicated gates. (**I**) Experimental design of B16F1 tumor cell killing assays. CD8⁺ T cells were isolated from the hearts or tumors of B16F1 melanoma-bearing mice, expanded for 1 week, pretreated with vehicle or ACT-777991 for 24 h, then co-cultured with B16F1 cells for 24 h before flow cytometric analysis of B16F1 apoptosis. (**J**) Representative flow cytometry plots (left) and quantification (right) of B16F1 apoptosis following co-culture with vehicle- or ACT-777991-treated heart- or tumor-derived CD8⁺ T cells. Numbers indicate the percentages of cells within the indicated gates. Data are presented as mean ± SEM. Statistical significance was determined using Brown-Forsythe and Welch ANOVA followed by Dunnett’s T3 multiple-comparisons test (D, G, H, and J). ns, not significant; \**P* < 0.05, \*\**P* < 0.01, \*\*\**P* < 0.001, \*\*\*\**P* < 0.0001.

We next tested whether CXCR3 inhibition enhanced antitumor phenotype *in vitro*. CD8⁺ T cells isolated from either the hearts or tumors of melanoma-bearing mice were expanded *in vitro* and treated with vehicle or ACT-777991 before co-culture with B16F1 melanoma cells (**Fig. 2I**). In contrast to the enhanced tumor control observed *in vivo* (**Fig. 1J**), ACT-777991 significantly reduced the ability of both heart-derived and tumor-derived CD8⁺ T cells to induce B16F1 melanoma cell apoptosis (**Fig. 2J**). Thus, CXCR3 inhibition suppressed CD8⁺ T-cell cytotoxicity outside the tissue environment irrespective of tissue origin, suggesting that the divergent functional consequences of CXCR3 perturbation in the heart and tumor *in vivo* may depend on features of the local tissue environment.

### Pharmacological CXCR3 inhibition reduces cardiac while enhancing tumor CD8 T-cell cytotoxicity

To test this, we administered melanoma-bearing ICIM mice with IgG, ICI alone, ICI + vehicle, ICI + dexamethasone, or ICI + ACT-777991 (**Fig. 3A**). Dexamethasone, a corticosteroid representative of the current first-line treatment for ICIM, was included as a relevant comparator (*11*). Compared with ICI + vehicle or dexamethasone, ICI + ACT-777991 enhanced the antitumor efficacy of immune checkpoint blockade, resulting in significantly reduced tumor growth throughout treatment and lowered tumor burden at the study endpoint (**Fig. 3B** and **fig. S3A**). In contrast, dexamethasone failed to improve tumor control. Moreover, relative to ICI + vehicle, ACT-777991 improved event-free survival and markedly reduced myocardial inflammation, cardiomyocyte apoptosis, and serum cTnI (**Fig. 3, C** to **F** and **fig. S3B**). Together, pharmacologic CXCR3 inhibition simultaneously attenuating cardiac injury and enhancing tumor control *in vivo*, recapitulating the divergent phenotype observed with genetic *Cxcr3* deficiency,

**Fig. 3.**
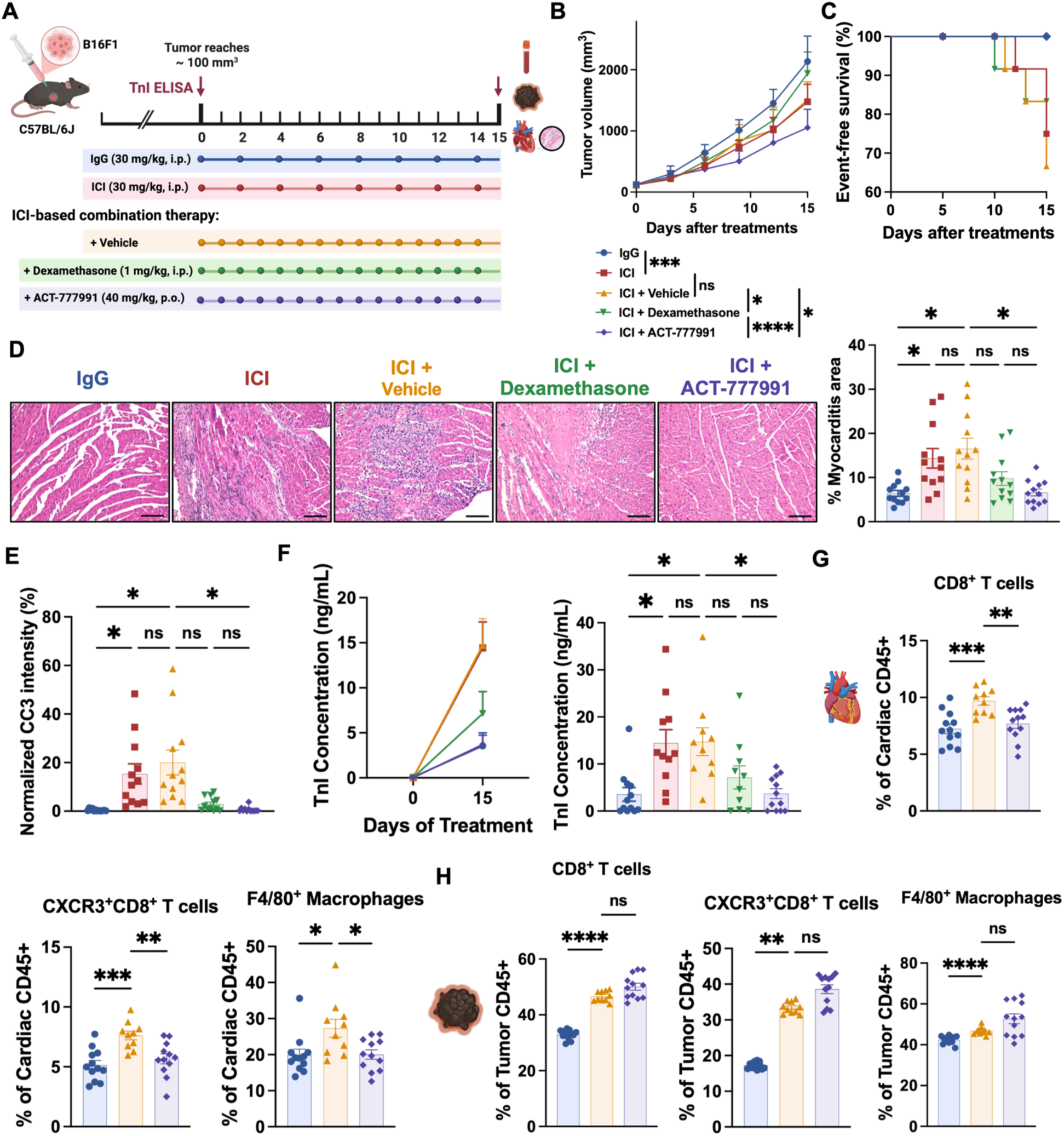
CXCR3 blockade attenuates ICI-induced myocarditis while enhancing tumor control *in vivo*. (**A**) Experimental design of the B16F1 melanoma-bearing ICIM model (n = 12 mice per group). C57BL/6J mice bearing subcutaneous B16F1 tumors were treated with IgG or ICIs (30 mg/kg, i.p.). ICI-treated mice additionally received vehicle, dexamethasone (1 mg/kg, i.p.), or ACT-777991 (40 mg/kg, p.o.). Serum cTnI was measured at baseline and study endpoint, and hearts and tumors were collected at the endpoint for histological and flow cytometric analyses. (**B**) Tumor growth curves in the indicated treatment groups. (**C**) Event-free survival of the indicated treatment groups. Event-free survival, defined as survival without histologically confirmed myocarditis through day 15. Mice with histologically confirmed myocarditis at day 15, as well as mice that died before day 15 and had histologically confirmed myocarditis, were considered events. (**D**) Representative H&E-stained cardiac sections (left) and quantification of myocarditis area (right) at study endpoint. Scale bars, 100 *μ*m. (**E**) Quantification of CC3 signal in cardiomyocytes at study endpoint. (**F**) Longitudinal serum cTnI concentrations (left) and endpoint serum cTnI concentrations (right) in the indicated treatment groups. (**G**) Flow cytometric quantification of CD8⁺ T cells, CXCR3⁺CD8⁺ T cells, and F4/80⁺ macrophages among cardiac CD45⁺ leukocytes at study endpoint. (**H**) Flow cytometric quantification of CD8⁺ T cells, CXCR3⁺CD8⁺ T cells, and F4/80⁺ macrophages among tumor-infiltrating CD45⁺ leukocytes at study endpoint. Data are presented as mean ± SEM. Endpoint tumor volumes were analyzed using one-way ANOVA followed by Dunnett’s multiple-comparisons test (B). Statistical significance in (D-H) was determined using Brown-Forsythe and Welch ANOVA followed by Dunnett’s T3 multiple-comparisons test. ns, not significant; \**P* < 0.05, \*\**P* < 0.01, \*\*\**P* < 0.001, \*\*\*\**P* < 0.0001.

To determine whether the divergent effects of CXCR3 inhibition on the heart and tumor were associated with changes in overall immune-cell abundance, we next profiled immune-cell populations in both the heart and tumor by flow cytometry (**Fig. 3, G** and **H**, and **fig. S3**, **C** to **E**). In the heart, ACT-777991 significantly reduced the frequencies of total CD8⁺ T cells, CXCR3⁺ CD8⁺ T cells, and F4/80⁺ macrophages, but not CD4⁺ T cells (**Fig. 3G** and fig. **S3C**), consistent with attenuated cardiac immune infiltration. In tumors, however, the frequencies of these major immune populations were largely preserved following ACT-777991 treatment (**Fig. 3H** and **fig. S3D**). Thus, changes in immune-cell abundance alone could not fully account for the enhanced antitumor response, prompting us to investigate whether CXCR3 inhibition altered the functional states of CD8⁺ T cells across these tissue environments.

### Pharmacological CXCR3 inhibition in vivo results in divergent CD8+ T-cell transcriptomics in heart and tumor

To define the CD8⁺ T-cell states associated with these divergent responses to CXCR3 inhibition, we performed integrated single-cell transcriptomic, paired T-cell receptor (TCR), and Cellular Indexing of Transcriptomes and Epitopes (CITE)-seq profiling of blood, heart, and tumor cells from mice receiving IgG-, ICI + vehicle-, and ICI + ACT-777991 treatment. Unsupervised clustering identified T cells, NK cells, B cells, myeloid cells, neutrophils, endothelial cells, and melanoma cells (**Fig. 4A** and **fig. S4**, **A** and **B**). Consistent with our flow cytometric analyses (**Fig. 3, G** and **H**), compared to vehicle, ACT-777991 reduced the abundance of T cells in the heart, whereas the overall immune-cell composition of tumors remained largely unchanged (**Fig. 4A**). The frequency of circulating melanoma cells was comparable between vehicle- and ACT-777991-treated mice (**fig. S4C**), indicating that CXCR3 inhibition did not broadly alter the systemic distribution of tumor cells. Thus, enhanced tumor control upon CXCR3 inhibition could not be explained by increased abundance of major tumor-infiltrating immune populations.

**Fig. 4.**
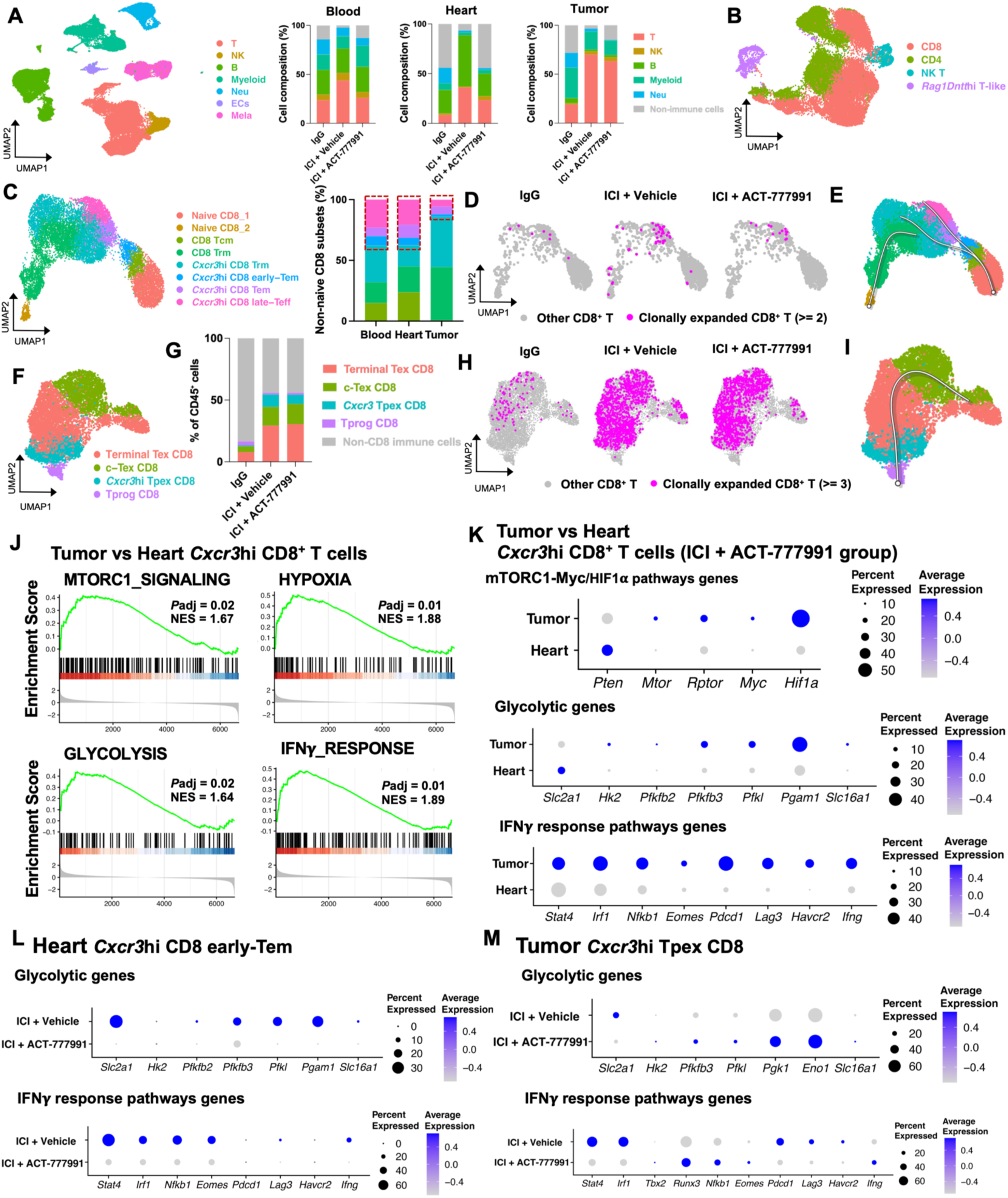
CXCR3 blockade differentially regulates metabolic and IFNγ-response programs in cardiac and tumor CD8⁺ T cells. (**A**) UMAP visualization of major cell populations identified by single-cell RNA sequencing of blood, heart, and tumor tissues from IgG (n = 7), ICI + Vehicle (n = 6), and ICI + ACT-777991 (n = 6) mice (left), with relative cell-type composition across tissues and treatment groups (right). (**B**) UMAP visualization of T-cell populations, including CD8⁺ T cells, CD4⁺ T cells, NK T cells, and *Rag1Dnmt1*hi T-like cells. (**C**) UMAP visualization of CD8⁺ T cell states (left) and relative distribution of non-naive CD8⁺ T cell states across blood, heart, and tumor tissues (right). (**D**) UMAP visualization of clonally expanded cardiac CD8⁺ T cells (clone size ≥ 2) in the indicated treatment groups. (**E**) Pseudotime trajectory of CD8⁺ T cell states across blood, heart, and tumor tissues. (**F**) UMAP visualization of tumor-infiltrating CD8⁺ T-cell states, including terminal Tex, c-Tex, *Cxcr3*hi Tpex, and Tprog populations. (**G**) Relative distribution of tumor-infiltrating CD8⁺ T cell states across treatment groups. (**H**) UMAP visualization of clonally expanded tumor-infiltrating CD8⁺ T cells (clone size ≥ 3) in the indicated treatment groups. (**I**) Pseudotime trajectory analysis of tumor-infiltrating CD8⁺ T-cell subsets. (**J**) Gene set enrichment analysis comparing tumor- and heart-derived *Cxcr3*hi CD8⁺ T cells, showing mTORC1 signaling, hypoxia, glycolysis, and IFNγ-response pathways. (**K**) Dot plots showing expression of mTORC1-Myc/HIF1α pathway genes, glycolytic genes, and IFNγ-response genes in tumor- versus heart-derived *Cxcr3*hi CD8⁺ T cells from ICI + ACT-777991-treated mice. (**L**) Dot plots showing glycolytic and IFNγ-response gene expression in cardiac *Cxcr3*hi CD8⁺ early-Tem cells from ICI + Vehicle- and ICI + ACT-777991-treated mice. (**M**) Dot plots showing glycolytic and IFNγ-response gene expression in tumor *Cxcr3*hi Tpex CD8⁺ T cells from ICI + Vehicle- and ICI + ACT-777991-treated mice.

We next resolved tissue-associated CD8⁺ T-cell states in greater detail. Re-clustering the T-lineage compartment identified CD8, CD4, NK T, along with a small *Rag1Dntt*hi T-like population (**Fig. 4B** and **fig. S4**, **D** and **E**). We then focused on CD8⁺ T cells and identified multiple transcriptionally distinct states, including two naive populations, central-memory (Tcm), tissue-resident memory (Trm), *Cxcr3*hi Trm, and multiple *Cxcr3*hi effector populations, including *Cxcr3*hi early effector-memory (early-Tem), *Cxcr3*hi terminal effector-memory (Tem), and *Cxcr3*hi late effector (late-Teff) states (**Fig. 4C** and **fig. S4**, **F** to **H**). The *Cxcr3*hi effector populations formed a progressive differentiation continuum from *Il7r*^hi^*Sell*^low^*Cx3cr1*^-^ early-Tem, through *Il7r*^+^*Sell*^-^*Cx3cr1*^+^ Tem, to *Il7r*^-^*Sell*^-^*Cx3cr1*^hi^*Klrg1*^hi^ late-Teff states (*29*, *30*). Among non-naive CD8⁺ T cells, the blood and heart were enriched for *Cxcr3*hi effector populations, including early-Tem, Tem, and late-Teff cells. In contrast, tumor-infiltrating CD8⁺ T cells were predominantly composed of Trm populations. Thus, CD8⁺ T cells occupied distinct differentiation states in the heart and tumor, providing a cellular context for the divergent responses to CXCR3 perturbation observed in these tissues. We therefore examined the cardiac and tumor CD8⁺ T-cell compartments separately.

We first sought to define the CD8⁺ T-cell population associated with cardiac inflammation. Integration of paired TCR sequencing revealed that clonally expanded cardiac CD8⁺ T cells localized predominantly within the *Cxcr3*hi effector compartment following ICI treatment (**Fig. 4D** and **fig. S4I**), identifying this compartment as a major site of antigen-experienced CD8⁺ T-cell expansion in the inflamed heart. ACT-777991 reduced the frequency of clonally expanded cardiac CD8⁺ T cells relative to vehicle treatment, consistent with a role for CXCR3 in the accumulation of pathogenic cardiac T-cell clones during ICIM. Pseudotime analysis positioned *Cxcr3*hi CD8 early-Tem cells upstream of progressively differentiated *Cxcr3*hi Tem and late-Teff populations (**Fig. 4E**), consistent with a trajectory from an early effector-memory state toward more differentiated cardiac effector state. We next examined tumor-infiltrating CD8⁺ T cells, which exhibited a distinct landscape dominated by tissue-resident populations rather than the *Cxcr3*hi effector states enriched in the heart. Given the established importance of tissue-resident and progenitor-exhausted (Tpex) CD8⁺ T-cell populations in sustaining antitumor immunity during checkpoint blockade (*31–33*), we reclustered tumor-infiltrating CD8⁺ T cells to resolve their differentiation and functional states in greater detail. This analysis identified four major tumor-associated CD8⁺ T-cell states, including terminally exhausted (terminal Tex), cycling exhausted (c-Tex), *Cxcr3*hi Tpex, and progenitor-like (Tprog) populations (**Fig. 4F** and **fig. S5A**). These populations exhibited transcriptional features consistent with progressive differentiation from Tprog (*Tcf7*^hi^*Pdcd1*^-^*Havcr2*^-^) and Tpex (*Tcf7*^hi^*Pdcd1*^hi^*Havcr2*^-^) states toward c-Tex (*Tcf7*^-^*Pdcd1*^hi^*Havcr2*^hi^Mki67^hi^) and terminal Tex (*Tcf7*^-^*Pdcd1*^hi^*Havcr2*^hi^Mki67^-^) states (*34–36*). Unlike the cardiac compartment, ACT-777991 did not substantially alter the relative abundance of these tumor CD8⁺ T-cell subsets (**Fig. 4G**). Likewise, paired TCR sequencing demonstrated highly comparable patterns of clonal expansion between vehicle- and ACT-777991-treated tumors (**Fig. 4H** and **fig. S5**, **B** and **C**), indicating that CXCR3 inhibition preserves the overall differentiation landscape and antigen-driven clonal responses of tumor-infiltrating CD8⁺ T cells. Pseudotime analysis positioned *Cxcr3*hi Tpex cells at a key intermediate differentiation state linking Tprog cells to terminally exhausted populations (**Fig. 4I**), consistent with the established role of Tpex cells as a self-renewing progenitor population that sustains CD8⁺ T-cell responses during immune checkpoint blockade and gives rise to downstream exhausted effector states (*37*, *38*). Together, these analyses identified cardiac *Cxcr3*hi CD8 early-Tem cells and tumor *Cxcr3*hi Tpex CD8 cells as prominent CXCR3-associated CD8⁺ T-cell states in the two tissues, raising the question of how CXCR3 signaling is translated into divergent functional responses across these tissue environments.

To begin addressing this question, we compared the transcriptomic profiles of *Cxcr3*hi CD8⁺ T cells from the heart and tumor to identify molecular programs associated with their divergent tissue responses. Gene set enrichment analysis (GSEA) revealed marked pathway-level differences between cardiac and tumor *Cxcr3*hi CD8⁺ T cells (**Fig. 4J** and **fig. S5D**; **table S1**). Relative to their cardiac counterparts, tumor-derived *Cxcr3*hi CD8⁺ T cells exhibited significant enrichment of pathways associated with mTORC1 signaling, hypoxia adaptation, glycolysis, and IFNγ responses. To determine whether these tissue-associated differences were evident within individual treatment groups, we next examined representative pathway genes separately in ACT-777991- and vehicle-treated mice. In the ICI + ACT-777991 group, tumor-derived *Cxcr3*hi CD8⁺ T cells exhibited higher expression levels of genes associated with mTORC1-MYC/HIF1α signaling (*Mtor*, *Rptor*, *Myc*, *Hif1α*), accompanied by lower expression of *Pten*, a negative regulator of PI3K-AKT-mTORC1 signaling (*39*); increased expression of glycolytic genes (*Hk2*, *Pfkfb2*, *Pfkfb3*, *Pfkl*, *Pgam1*, *Slc16a1*), and IFNγ response-associated genes (*Stat4*, *Irf1*, *Nfkb1*, *Eomes*, and *Ifng*) compared with their cardiac counterparts (**Fig. 4K**). Comparable tissue-specific expression patterns were also observed in the ICI + vehicle group (**fig. S5E**). These findings revealed distinct metabolic and effector programs in cardiac and tumor *Cxcr3*hi CD8⁺ T cells that were evident within both treatment conditions.

We next asked whether CXCR3 inhibition differentially altered these molecular programs in the tissue-associated CD8⁺ T-cell states identified above. In cardiac *Cxcr3*hi CD8 early-Tem cells, ACT-777991 treatment suppressed glycolytic and inflammatory transcriptional programs, characterized by reduced expression of glycolytic genes and IFNγ-associated regulators (**Fig. 4L**). In contrast, tumor *Cxcr3*hi Tpex CD8 cells exhibited the opposite response, with ACT-777991 increasing expression of glycolytic genes and IFNγ -associated regulators (*Runx3*, *Nfkfb1*, *Eomes*, and *Ifng*), while reducing exhaustion-associated markers (*Pdcd1*, *Lag3*, and *Havcr2*) (**Fig. 4M**). Thus, CXCR3 inhibition elicited divergent transcriptional responses in cardiac and tumor *Cxcr3*hi CD8⁺ T-cell states, suggesting the local tissue environment may determine how CXCR3 inhibition is translated into downstream metabolic and functional programs.

### The CXCL9/10–CXCR3 recruitment axis is conserved in the melanoma-bearing ICIM model

Before directly investigating the mechanisms underlying the divergent CXCR3-dependent responses across tissues, we asked whether the CXCL9/10–CXCR3-dependent macrophage–CD8⁺ T-cell recruitment axis identified in our previous tumor-free ICIM model (*16*) was preserved in the melanoma-bearing setting. Re-clustering of the myeloid compartment identified distinct monocyte and macrophage populations, including CXCL9/10-expressing inflammatory macrophages (*Cxcl9Cxcl10*hi Mac) (**fig. S6**, **A** to **D**). Cell–cell communication analysis further identified *Cxcl9Cxcl10*hi Mac as a prominent source of CXCL signaling toward *Cxcr3*hi CD8⁺ T cells (**fig. S6**, **E** to **K**). Consistent with this interaction, cardiac macrophages promoted CXCR3-dependent migration of activated mouse CD8⁺ T cells, which was reduced by ACT-777991 treatment (**fig. S6L**). Analogous migration assays using human iPSC-derived inflammatory macrophages showed enhanced migration of WT CD8⁺ T cells but markedly impaired migration of *CXCR3*-deficient CD8⁺ T cells (**fig. S6M**). Together, these findings confirmed preservation of the CXCL9/10–CXCR3-dependent macrophage–CD8⁺ T-cell recruitment axis in the melanoma-bearing ICIM model and its conservation across mouse and human systems.

### Oxygen tension determines the metabolic and functional output of CXCR3 signaling in CD8⁺ T cells

We next returned to the divergent CD8⁺ T-cell responses in the heart and tumor to identify features of the local tissue environment that could account for the distinct downstream consequences of CXCR3 inhibition. The enrichment of hypoxia-associated programs in tumor-derived *Cxcr3*hi CD8⁺ T cells (**Fig. 4, J** and **K**, and **fig. S5E**) pointed to oxygen availability as a candidate environmental determinant. Consistent with the distinct oxygen environments of cardiac tissue and hypoxic solid tumors (*40*, *41*), pimonidazole staining of the melanoma-bearing ICIM model confirmed substantially greater hypoxia within tumors than in the heart (**Fig. 5, A** and **B**). In human metastatic melanoma, oxygen measurements have revealed a median pO_2_ of 11.6 mmHg (∼1.5% O_2_), with site-dependent median values ranging from 6.7 to 17.1 mmHg (∼0.9%-2.3% O_2_) (*40*, *42*). Previous studies have also used 3% O_2_ to model melanoma-associated hypoxia, including studies examining tumor-specific T-cell responses against B16 melanoma under 21% and 3% O_2_ (*43–45*). We therefore initially compared 21% and 3% O_2_, using 3% O_2_ as a moderate hypoxic condition to investigate whether oxygen availability modifies the consequences of CXCR3 perturbation.

**Fig. 5.**
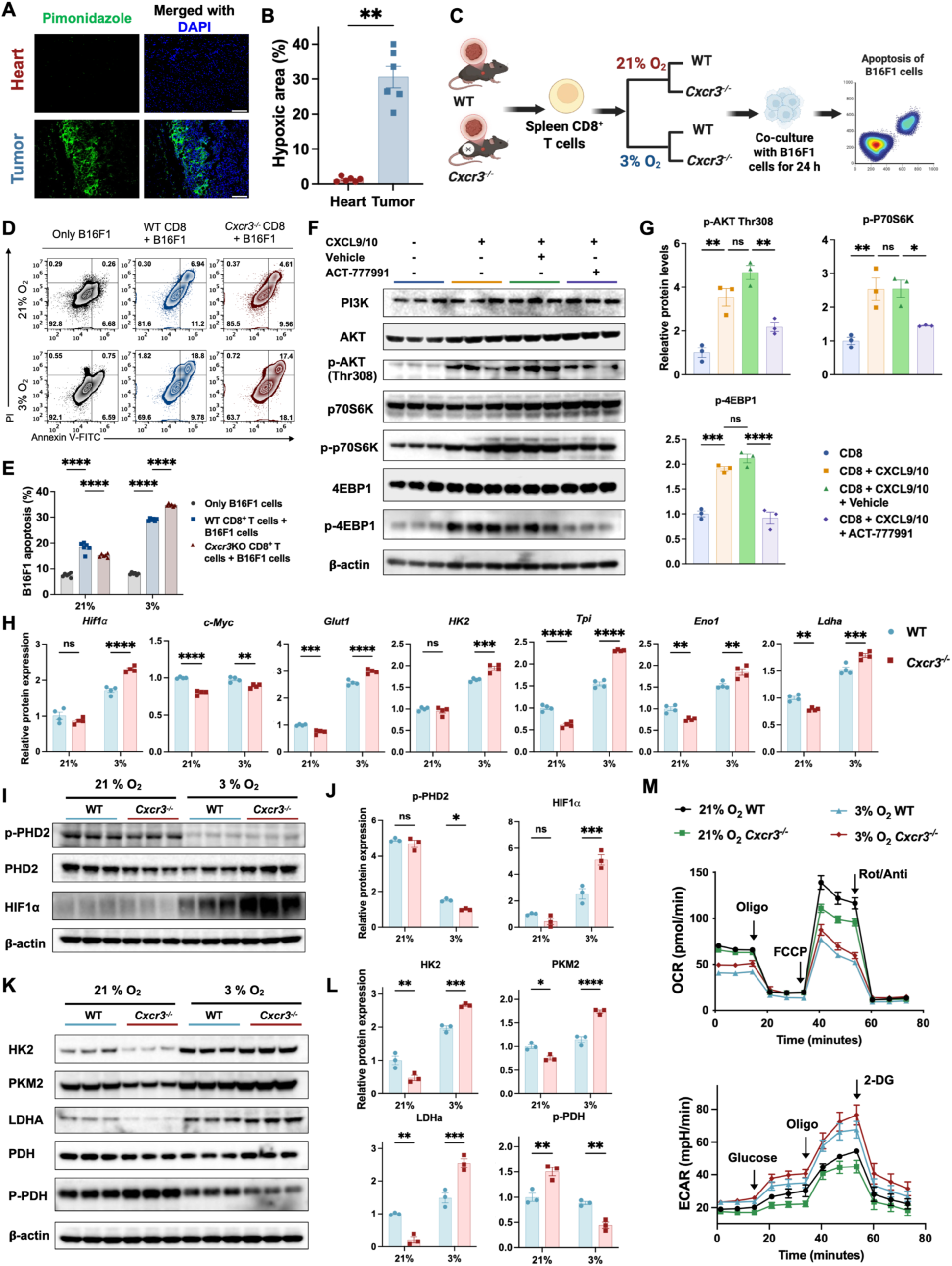
Oxygen availability determines the metabolic and functional consequences of CXCR3 signaling in CD8⁺ T cells. **(A**) Representative pimonidazole staining of heart and B16F1 tumor tissues showing differential tissue oxygenation. Pimonidazole (green) and DAPI (blue) are shown. Scale bars, 100 *μ*m. (**B**) Quantification of pimonidazole-positive hypoxic area in heart and tumor tissues. (**C**) Experimental design of B16F1 cytotoxicity assays. WT or *Cxcr3^-/-^* splenic CD8⁺ T cells were cultured under 21% or 3% O_2_ and co-cultured with B16F1 cells for 24 h. B16F1 apoptosis was assessed by flow cytometry. (**D**) Representative flow cytometry plots showing Annexin V and propidium iodide (PI) staining of B16F1 cells cultured alone or cocultured with WT or *Cxcr3^-/-^* CD8⁺ T cells under 21% or 3% O_2_. Numbers indicate the percentages of cells within the indicated gates. (**E**) Quantification of apoptotic B16F1 cells under the indicated conditions. (**F**) Representative immunoblots of PI3K, AKT, phospho-AKT (Thr308), p70S6K, phospho-p70S6K, 4EBP1, and phospho-4EBP1 in CD8⁺ T cells treated with CXCL9/10 in the presence of vehicle or ACT-777991. β-actin served as a loading control. (**G**) Quantification of phospho-AKT (Thr308), phospho-p70S6K, and phospho-4EBP1 protein levels from (F). (**H**) Relative expression of *Hif1α*, *c-Myc*, and the glycolysis-associated genes *Glut1*, *Hk2*, *Tpi*, *Eno1*, and *Ldha* in WT and *Cxcr3^-/-^* CD8⁺ T cells cultured under 21% or 3% O_2_. (**I**) Representative immunoblots of phospho-PHD2, PHD2, and HIF1α in WT and *Cxcr3^-/-^* CD8⁺ T cells cultured under 21% or 3% O_2_. β-actin served as a loading control. (**J**) Quantification of phospho-PHD2 and HIF1α protein levels from (I). (**K**) Representative immunoblots of HK2, PKM2, LDHA, PDH, and phospho-PDH in WT and *Cxcr3^-/-^* CD8⁺ T cells cultured under 21% or 3% O_2_. β-actin served as a loading control. (**L**) Quantification of HK2, PKM2, LDHA, and phospho-PDH protein levels from (K). (**M**) Seahorse extracellular flux analysis of WT and *Cxcr3^-/-^* CD8⁺ T cells cultured under 21% or 3% O_2_. Oxygen consumption rate (OCR; top) was measured during sequential addition of oligomycin (Oligo), FCCP, and rotenone/antimycin A (Rot/Anti); extracellular acidification rate (ECAR; bottom) was measured during sequential addition of glucose, oligomycin, and 2-deoxy-D-glucose (2-DG). Data are presented as mean ± SEM. Statistical significance was determined using two-tailed unpaired Welch’s t-tests (B), two-way ANOVA followed by Šídák’s multiple-comparisons test (E, H, J, and L) and Brown-Forsythe and Welch ANOVA followed by Dunnett’s T3 multiple-comparisons test (G). ns, not significant; \**P* < 0.05, \*\**P* < 0.01, \*\*\**P* < 0.001, \*\*\*\**P* < 0.0001.

To examine this mechanism under experimentally controlled conditions, we established an *in vitro* system in which oxygen availability could be manipulated independently of tissue-specific factors. To isolate the effects of oxygen from other tissue-specific factors, splenic CD8⁺ T cells from WT and *Cxcr3^-/-^* mice were used as a tractable system to examine intrinsic CXCR3-dependent responses under 21% and 3% O_2_. We first asked whether oxygen availability alone was sufficient to alter the functional consequence of *Cxcr3* deficiency. WT and *Cxcr3^-/-^* CD8⁺ T cells cultured under the indicated oxygen conditions were co-cultured with B16F1 melanoma cells as a standardized functional readout (**Fig. 5C**). Under 21% O_2_, *Cxcr3* deficiency significantly impaired CD8⁺ T-cell-mediated cytotoxicity, resulting in reduced B16F1 cell apoptosis compared with WT controls (**Fig. 5, D** and **E**). In contrast, under 3% O_2_, *Cxcr3* deficiency enhanced CD8⁺ T-cell cytotoxicity and induced substantially greater B16F1 cell apoptosis. Thus, oxygen availability was sufficient to reverse the functional consequence of *Cxcr3* deficiency, recapitulating the opposing phenotypes observed in the heart and tumor *in vivo*.

To define the molecular mechanism underlying this oxygen-dependent functional switch, we next investigated the signaling pathways downstream of CXCR3. Our single-cell transcriptomic analyses revealed differential enrichment of mTORC1 signaling between cardiac and tumor *Cxcr3*hi CD8⁺ T cells (**Fig. 4J**), suggesting that this pathway may contribute to their divergent metabolic and functional states. Given the established coupling of CXCR3 to PI3K-AKT signaling (*46*, *47*), and the broader role of the PI3K-AKT-mTORC1 pathway in regulating T cell metabolism and effector function (*48–50*), we first examined activation of this pathway following CXCL9/10 stimulation under both oxygen-rich and oxygen-restricted conditions. Because mTORC1 activity is commonly assessed by phosphorylation of its canonical downstream substrates (*51*, *52*), we measured AKT phosphorylation together with phosphorylation of p70S6K and 4EBP1 as functional readouts of pathway activation. Under 21% O_2_, CXCL9/10 robustly increased phosphorylation of AKT (Thr308), p70S6K, and 4EBP1, whereas ACT-777991 markedly attenuated phosphorylation of all the three signaling molecules (**Fig. 5, F** and **G**). A similar inhibitory effect of ACT-777991 on PI3K-AKT-mTORC1 signaling was also observed under 3% O_2_ (**fig. S7**, **A** and **B**), indicating that CXCR3 regulates this signaling axis under both oxygen conditions.

Given the central role of the PI3K-AKT-mTORC1 axis in coordinating metabolic reprogramming during T-cell activation (*48*, *53*, *54*), we next investigated how oxygen availability reshapes the downstream metabolic consequences of CXCR3 inhibition. We therefore examined the expression of the principal metabolic regulators *Hif1α* and *c-Myc* together with representative glycolytic genes under 21% O_2_ and 3% O_2_ conditions (**Fig. 5H** and **fig. S7**, **C** to **E**) (*55*, *56*). Under 21% O_2_, *Cxcr3* deficiency markedly reduced *Myc* expression while *Hif1α* expression remained largely unchanged, accompanied by coordinated downregulation of multiple glycolytic genes, including *Glut1*, *Hk2*, *Gpi*, *Pfkl*, *Tpi*, *Pgk1*, *Pkl*, *Pgam1*, *Eno1*, *Pkm2*, *Ldha*, and *Mct4*. In contrast, under 3% O_2_, *Myc* expression remained similarly suppressed, yet *Hif1α* expression was significantly increased and glycolytic genes were broadly upregulated in *Cxcr3^-/-^* CD8⁺ T cells relative to WT controls (**Fig. 5H** and **fig. S7**, **D** and **E**). These findings revealed that although *Cxcr3* deficiency consistently suppressed MYC expression under both oxygen conditions, glycolytic gene expression became selectively enhanced under 3% O_2_. This unexpected dissociation between MYC expression and glycolytic gene induction suggested the involvement of additional oxygen-dependent regulators in metabolic remodeling following CXCR3 inhibition. Given the concomitant increase in *Hif1α* expression under 3% O_2_, we therefore hypothesized that HIF1α might contribute to this enhanced glycolytic program. Consistent with these transcriptional changes, HIF1α protein abundance remained comparably low in WT and *Cxcr3^-/-^* CD8⁺ T cells under 21% O_2_ but accumulated to substantially higher levels in *Cxcr3^-/-^* CD8⁺ T cells under 3% O_2_ (**Fig. 5, I** and **J**). Notably, enhanced HIF1α accumulation was accompanied by reduced phosphorylation of PHD2, a key regulator of HIF1α stability through oxygen-dependent prolyl hydroxylation and subsequent proteasomal degradation (*57*). On the basis of previous studies implicating p70S6K in the regulation of PHD2 activity (*58*, *59*), the coordinated reduction in p70S6K phosphorylation under 3% O_2_ (**fig. S7B**), together with decreased PHD2 phosphorylation, provides a potential mechanistic link between attenuation of PI3K-AKT-mTORC1 signaling and enhanced HIF1α abundance under hypoxic conditions. This oxygen-dependent divergence was further reflected at the level of glycolytic proteins. Under 21% O_2_, reduced expression of glycolytic enzymes, including HK2, PKM2, and LDHA, closely paralleled inhibition of the PI3K-AKT-mTORC1-MYC pathway (**Fig. 5, K** and **L**). In contrast, under 3% O_2_, glycolytic protein and HIF1α expression was markedly increased in *Cxcr3^-/-^* CD8⁺ T cells despite persistent suppression of the PI3K-AKT-mTORC1-MYC axis, accompanied by reduced inhibitory phosphorylation of PDH.

To determine whether these molecular changes translated into altered cellular metabolism, we performed Seahorse extracellular flux analysis (**Fig. 5M**). Under 21% O_2_, *Cxcr3* deficiency reduced both oxygen consumption rate (OCR) and extracellular acidification rate (ECAR), indicating impaired mitochondrial respiration and glycolytic activity. In contrast, under 3% O_2_, *Cxcr3^-/-^* CD8⁺ T cells exhibited increased or maintained OCR and ECAR relative to WT controls, demonstrating preservation of metabolic activity under hypoxia. Collectively, these findings indicate that oxygen availability redirects the metabolic consequences of CXCR3 perturbation, linking *Cxcr3* deficiency to suppressed glycolytic activity under 21% O_2_ but enhanced HIF1α-associated glycolytic activity under 3% O_2_.

### Determination of causal mechanistic pathways downstream of CXCR3 by oxygen tension

Our single-cell analyses identified IFNγ-response programs were suppressed in cardiac *Cxcr3*hi early-Tem cells but enhanced in tumor *Cxcr3*hi Tpex cells following CXCR3 inhibition (**Fig. 4, J** to **M**). Together with the identified oxygen-dependent metabolic divergence (**Fig. 5, K** to **M**), these observations prompted us to determine how distinct metabolic programs are translated into CD8⁺ T-cell effector function. Given the central role of IFNγ in both antitumor immunity and immune-mediated cardiac injury (*11*, *60–62*), we used IFNγ production as a functional readout of CXCR3-dependent T-cell activity under different oxygen tensions. We first examined the temporal development of IFNγ responses in WT and *Cxcr3^-/-^* CD8⁺ T cells cultured under 21% or 3% O_2_ (**Fig. 6A** and **fig. S8A**). Under 21% O_2_, *Cxcr3^-/-^* CD8⁺ T cells consistently exhibited a lower frequency of IFNγ⁺ cells than WT cells throughout the four-day activation period. Under 3% O_2_, however, the frequency of IFNγ⁺ cells was comparable between WT and *Cxcr3^-/-^* cells at day 1 but became significantly higher in *Cxcr3^-/-^* cells from day 2 onward. Thus, oxygen tension is sufficient to reverse the functional consequence of CXCR3 loss at the level of cytokine production, paralleling the oxygen-dependent metabolic and cytotoxic phenotypes (**Fig. 5, C** to **M**). Notably, the opposing effects of CXCR3 loss were therefore clearly established by day 2 and remained evident at day 3, providing a rationale for performing mechanistic and functional analyses within this time frame. We next sought to identify the metabolic pathways responsible for these opposing IFNγ responses under distinct oxygen conditions.

**Fig. 6.**
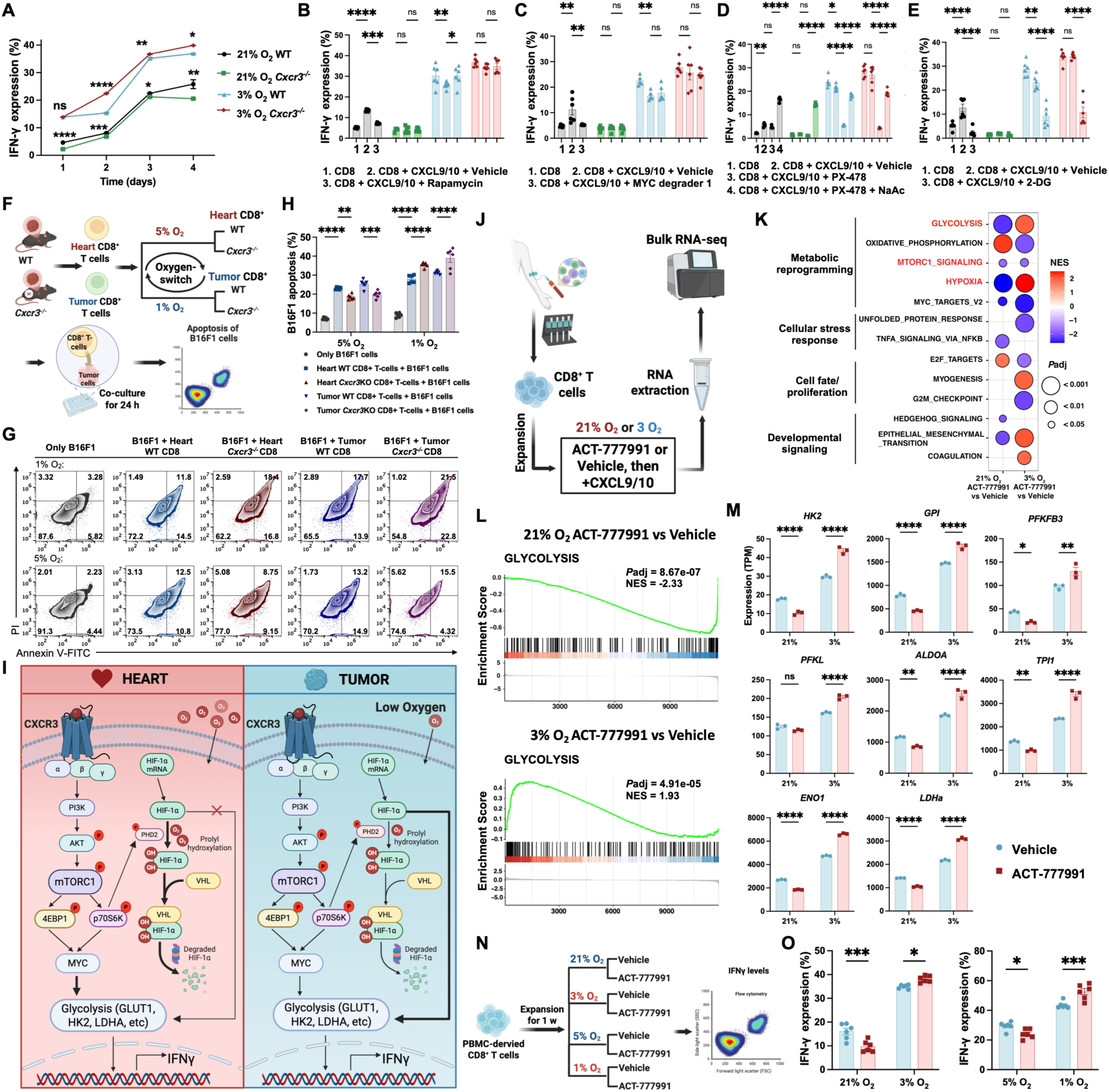
Oxygen availability determines CXCR3-dependent signaling, metabolic, and functional outputs across mouse and human CD8⁺ T cells. **(A)** Time-course flow cytometric quantification of IFNγ expression in WT and *Cxcr3^-/-^* CD8⁺ T cells cultured under 21% or 3% O_2_ for the indicated times. (**B** to **E**) IFNγ production by WT and *Cxcr3^-/-^* CD8⁺ T cells under 21% or 3% O_2_ and stimulated with CXCL9/10 in the presence of vehicle, rapamycin, MYC degrader 1, PX-478, PX-478 plus sodium acetate (NaAc), or 2-deoxy-D-glucose (2-DG), as indicated. (**F**) Experimental design for reciprocal oxygen-switch experiments using WT and *Cxcr3^-/-^* CD8⁺ T cells isolated from the hearts or tumors of melanoma-bearing ICIM mice. Cells were expanded *in vitro* and cultured under 5% or 1% O_2_ oxygen conditions and subsequently co-cultured with B16F1 cells for 24 h. (**G**) Representative flow cytometry plots and (**H**) quantification of B16F1 apoptosis are shown. Numbers in flow cytometric gates indicate the percentages of cells within the indicated gates. (**I**) Proposed model of oxygen-dependent regulation of CXCR3 signaling and CD8⁺ T-cell effector function in the heart and tumor. (**J**) Experimental design for bulk RNA sequencing of human peripheral blood CD8⁺ T cells. Cells were expanded *ex vivo*, rested, and cultured under 21% or 3% O_2_ in the presence of vehicle or ACT-777991. After 30 min, CXCL9 and CXCL10 were added, and cells weremaintained under the designated oxygen condition for 48 hours before RNA sequencing. (**K**) Hallmark pathway enrichment analysis comparing ACT-777991- and vehicle-treated CD8⁺ T cells under 21% and 3% O_2_. Circle size indicates adjusted *P* value, and color indicates normalized enrichment score (NES). (**L**) GSEA of mTORC1 signaling and glycolysis in ACT-777991- versus vehicle-treated CD8⁺ T cells under 21% or 3% O_2_. (**M**) Expression of representative glycolytic genes in vehicle- and ACT-777991-treated CD8⁺ T cells cultured under 21% or 3% O_2_. Expression values are shown as transcripts per million (TPM), and differential expression analysis was assessed using DESeq2 with Benjamini–Hochberg correction for multiple testing. (**N**) Experimental design and (**O**) flow cytometric quantification of IFNγ expression in human PBMC-derived CD8⁺ T cells cultured under 21%, 3%, 5%, or 1% O_2_ in the presence of vehicle or ACT-777991. Data are presented as mean ± SEM. Statistical significance was determined using two-way ANOVA followed by Šídák’s multiple-comparisons test (A-D, H, and O). ns, not significant; \**P* < 0.05, \*\**P* < 0.01, \*\*\**P* < 0.001, \*\*\*\**P* < 0.0001.

Given our findings that, under 3% O_2_, *Cxcr3* deficiency suppresses the canonical PI3K-AKT-mTORC1-MYC axis while enhancing HIF1α-associated glycolytic activity (**Fig. 5, H** to **M** and **fig. S7**, **A** and **B**), we first examined the contribution of the mTORC1-MYC pathway to IFNγ production. Under 21% O_2_, CXCL9/10 stimulation increased IFNγ production in WT CD8⁺ T cells, whereas mTORC1 inhibition with rapamycin or MYC degrader 1 significantly attenuated this response (**Fig. 6, B** and **C**, and **fig. S8**, **B** and **C**) (*63*, *64*). In contrast, CXCL9/10 failed to increase IFNγ production in *Cxcr3^-/-^* CD8⁺ T cells, and neither rapamycin nor MYC degradation produced further effects, supporting an important role for CXCR3-dependent mTORC1-MYC signaling in IFNγ production under 21% O_2_. Under 3% O_2_, however, CXCL9/10 stimulation reduced IFNγ production in WT CD8⁺ T cells, and rapamycin restored IFNγ expression toward baseline levels (**Fig. 6B** and **fig. S8B**). Notably, MYC degradation failed to reproduce the effects of rapamycin under 3% O_2_ (**Fig. 6C** and **fig. S8C**), suggesting that the hypoxia-specific response to mTORC1 inhibition is not mediated through c-Myc. These findings indicate that mTORC1 and MYC become functionally uncoupled under oxygen-restricted conditions, raising the possibility that an alternative metabolic pathway supports CD8⁺ T-cell effector function under hypoxia.

Given the enhanced HIF1α abundance observed in *Cxcr3^-/-^* CD8⁺ T cells under 3% O_2_ (**Fig. 5, I** and **J**), we next asked whether HIF1α supports the hypoxia-associated effector response. We tested this pharmacologically using the HIF1α inhibitor PX-478 (*63*, *65*). Under 21% O_2_, PX-478 had minimal effects on IFNγ production (**Fig. 6D** and **fig. S8D**). In contrast, under 3% O_2_, HIF1α inhibition markedly reduced IFNγ production in both WT and *Cxcr3^-/-^* CD8⁺ T cells. Notably, PX-478 abolished the enhanced IFNγ production associated with *Cxcr3* deficiency, reducing cytokine expression to levels comparable to WT controls. These findings indicate that HIF1α supports IFNγ production under hypoxia and, importantly, is required for the enhanced effector response associated with *Cxcr3* deficiency. Because HIF1α is a central regulator of glycolytic adaptation under hypoxia (*56*, *66*, *67*), we next asked whether its support of IFNγ production was metabolically dependent. Cultures were supplemented with sodium acetate (NaAc), a cell-permeable precursor of acetyl-CoA (*68*). Remarkably, NaAc substantially restored IFNγ production following HIF1α inhibition in both WT and *Cxcr3^-/-^* CD8⁺ T cells under 21% and 3% O_2_ (**Fig. 6D** and **fig. S8D**). Under 21% O_2_, NaAc enhanced IFNγ expression even though PX-478 exerted only limited inhibitory effects, indicating that acetate availability can augment CD8⁺ T-cell effector function even when HIF1α activity is not a dominant determinant. Under 3% O_2_, where PX-478 substantially suppressed IFNγ production, NaAc partially restored IFNγ expression in both genotypes and markedly rescued the enhanced effector response of *Cxcr3^-/-^* CD8⁺ T cells. Collectively, these findings indicate that metabolic substrate availability is a key determinant of IFNγ production and further support a central role for HIF1α-dependent metabolic adaptation in sustaining CD8⁺ T-cell effector function under oxygen restriction.

To determine whether glycolysis is required for the enhanced effector function associated with HIF1α activation, we treated cells with the hexokinase-limited glucose analog 2-deoxyglucose (2-DG) (**Fig. 6E** and **fig. S8E**) (*69*, *70*). Under 21% O_2_, 2-DG reduced IFNγ production in both WT and *Cxcr3^-/-^* CD8⁺ T cells, indicating that basal glycolytic activity contributes to effector function irrespective of CXCR3 status. Under 3% O_2_, however, blocking glycolytic flux abolished the elevated IFNγ production associated with *Cxcr3* deficiency, reducing IFNγ expression to levels comparable to WT controls. Together with the HIF1α inhibition and acetate rescue experiments, these findings demonstrate that glycolysis is a key downstream metabolic pathway through which HIF1α maintains CD8⁺ T-cell effector function under oxygen-restricted conditions. Thus, although CXCR3 inhibition suppresses canonical PI3K-AKT-mTORC1-MYC signaling, hypoxic CD8⁺ T cells engage a HIF1α-dependent glycolytic program that augments IFNγ production.

Having defined the oxygen-dependent mechanisms governing the divergent functional consequences of *Cxcr3* deficiency in splenic CD8⁺ T cells under 21% and 3% O_2_, we next returned to tissue-derived CD8⁺ T cells to determine whether this oxygen-dependent regulation persisted under conditions more representative of the heart and tumor microenvironments. We therefore examined heart- and tumor-derived CD8⁺ T cells at 5% and 1% O_2_, respectively, closely modeling cardiac oxygenation and severe tumor hypoxia (**Fig. 6F** and **fig. S8F**) (*40*, *71*). Consistent with the oxygen-dependent phenotypes observed in splenic CD8⁺ T cells, *Cxcr3* deficiency reduced IFNγ production in heart-derived CD8⁺ T cells at 5% O_2_, whereas it enhanced IFNγ production in tumor-derived CD8⁺ T cells at 1% O_2_ (**fig. S8G**). To determine whether these divergent responses were dictated by oxygen availability rather than tissue origin, we reciprocally switched the oxygen conditions. Remarkably, heart-derived *Cxcr3^-/-^* CD8⁺ T cells acquired enhanced IFNγ production when cultured at 1% O_2_, whereas the enhanced IFNγ response of tumor-derived *Cxcr3^-/-^* CD8⁺ T cells was lost at 5% O_2_. These oxygen-dependent changes in IFNγ production were mirrored by CD8⁺ T-cell cytotoxicity, with reciprocal oxygen switching reversing the cytotoxic phenotypes of heart- and tumor-derived *Cxcr3^-/-^* CD8⁺ T cells (**Fig. 6, F** to **H**). Across the oxygen conditions examined (**Fig. 5, C** to **E**, **6, F** to **H**, and **fig. S8**, **F** and **G**), a consistent pattern emerged: *Cxcr3* deficiency suppressed CD8⁺ T-cell effector function under relatively oxygenated conditions (5% and 21% O_2_), whereas it enhanced effector function under oxygen-restricted conditions (1% and 3% O_2_).

Collectively, our findings support a model in which oxygen availability determines how CXCR3 perturbation is translated into metabolic and functional outputs in CD8⁺ T cells (**Fig. 6I**). In relatively oxygenated cardiac environments, CXCR3 supports CD8⁺ T-cell effector function through PI3K-AKT-mTORC1-Myc signaling. Consequently, CXCR3 inhibition suppresses glycolytic metabolism, IFNγ production, and inflammatory activity, thereby limiting immune-mediated cardiac injury. In contrast, under oxygen-restricted tumor conditions, CXCR3 inhibition suppresses mTORC1-MYC signaling and PHD2 phosphorylation, which enhanced HIF1α-dependent glycolytic program, resulting augmented IFNγ production and cytotoxic function. This oxygen-dependent metabolic rewiring provides a mechanistic framework for how CXCR3 inhibition can produce divergent immune outcomes across tissues, suppressing pathogenic cardiac CD8⁺ T-cell responses while enhancing antitumor immunity.

### Oxygen-dependent metabolic reprogramming downstream of CXCR3 is conserved in human CD8⁺ T cells

To determine whether the oxygen-dependent metabolic mechanisms identified in murine CD8⁺ T cells are conserved in humans, we cultured human peripheral blood CD8⁺ T cells under the same 21% and 3% O_2_ (used for mechanistic dissection in our murine studies) in the presence or absence of ACT-777991, and performed bulk RNA sequencing (**Fig. 6J**). Reduced oxygen availability induced the expected enrichment of hypoxia- and glycolysis-associated transcriptional programs regardless of CXCR3 inhibition (**fig. S9**, **A** and **B**; **table S2**). ACT-777991 suppressed mTORC1 signaling under both oxygen conditions but differentially altered downstream metabolic programs: hypoxia- and glycolysis-associated pathways were suppressed under 21% O_2_ but enhanced under 3% O_2_ (**Fig. 6, K** and **L** and **fig. S9**, **C** and **D**). Consistent with these pathway-level analyses, representative glycolytic genes, including *HK2*, *GPI*, *PFKFB3*, *PFKL*, *ALDOA*, *TPI1*, *PGK1*, *PGAM1*, *ENO1*, *PKM*, and *LDHA*, were broadly downregulated following CXCR3 inhibition under 21% O_2_ but upregulated under 3% O_2_ (**Fig. 6M** and **fig. S9**, **E** and **F**). Together, oxygen availability redirected the metabolic consequences of CXCR3 inhibition in human CD8⁺ T cells, closely recapitulating the response observed in murine cells.

We next asked whether this metabolic divergence was accompanied by corresponding changes in effector function. ACT-777991 reduced IFNγ production in human CD8⁺ T cells at 21% O_2_ but enhanced it at 3% O_2_ (**Fig. 6, N** and **O** and **fig. S9G**). We further examined this response at oxygen tensions more closely approximating the cardiac oxygenation and more severe tumor hypoxia. CXCR3 inhibition similarly reduced IFNγ production at 5% O_2_ but enhanced it at 1% O_2_ (**Fig. 6O**). Thus, across the oxygen conditions examined, CXCR3 inhibition enhanced IFNγ production in human CD8⁺ T cells at 1% and 3% O_2_, whereas the opposite response was observed at 5% and 21% O_2_. Collectively, these findings demonstrate that the oxygen-dependent metabolic and functional consequences of CXCR3 inhibition are conserved from murine to human CD8⁺ T cells, providing translational support for CXCR3-targeted strategies to limit cardiac immunopathology while enhancing antitumor immunity.

## Discussion

One of the major bottlenecks in modern immunomodulatory medicine is the limited ability to target specific tissues to achieve desired biological effects (*1*). This partly stems from our incomplete understanding of the local tissue signals that lead to diverse biological responses downstream of immunologic targets (*1*, *2*, *72*). Here, we identify oxygenation as one such tissue-specific signal that determines how CXCR3 signaling is translated into metabolic and functional outputs in CD8⁺ T cells. This oxygen dependence was reflected in the opposing functional responses to CXCR3 inhibition: CD8⁺ T-cell effector function was suppressed under relatively oxygenated conditions but enhanced under oxygen-restricted conditions. Reciprocal oxygen switching reversed these responses in heart- and tumor-derived CD8⁺ T cells independently of tissue origin, and this oxygen-dependent regulation was conserved in human CD8⁺ T cells. Thus, tissue oxygenation can act as an instructive environmental cue that shapes the functional consequences of CXCR3 perturbation.

Our findings reveal a previously unrecognized mechanism by which HIF1α rewires the metabolic and functional output of CXCR3 perturbation in CD8⁺ T cells under oxygen-restricted conditions. Several lines of prior evidence provide a framework for understanding this link between CXCR3 signaling, T-cell metabolism, and oxygen-responsive metabolic programs: CXCR3 can promote CD8⁺ T-cell glycolysis through mTOR–LDHA signaling (*73*); mTORC1–MYC drives T-cell metabolic reprogramming and effector function (*55*, *74*), whereas HIF1α supports glycolysis and effector function under oxygen limitation (*75–77*), including IFNγ production and antitumor responses (*68*). Our findings connect these regulatory axes: CXCR3 inhibition suppressed mTORC1–MYC signaling under both relatively oxygenated and oxygen-restricted conditions, but oxygen-restricted CD8⁺ T cells engaged HIF1α-dependent glycolysis that supported enhanced effector function. Thus, oxygen availability determines how CXCR3 perturbation is translated through distinct metabolic programs into CD8⁺ T-cell function. These findings suggest that environmentally responsive metabolic programs can provide an additional layer of immune-receptor regulation, allowing the same receptor perturbation to generate different functional outcomes across physiological contexts.

Growing evidence indicates that nutrients, metabolites, oxygen availability, and other features of tissue microenvironments can shape immune-cell signaling and function (*2*, *78*). Importantly, environmental cues can directly influence immune-receptor signaling; for example, extracellular potassium and methionine availability can modulate TCR signaling and thereby alter T-cell function (*79*, *80*). Our findings extend this concept by showing that tissue oxygenation can determine the functional consequences of perturbing a defined immune receptor, with CXCR3 providing one example of this principle. This principle might also be extended to other immune receptors, whose responses to therapeutic perturbation may similarly depend on the physiological environments in which they operate. Moreover, this framework may also help explain why perturbation of the same immune receptor can produce divergent outcomes across biological contexts. CXCR3 provides a relevant example, as both its activation and disruption have been associated with distinct effects across tumor models (*17*, *18*, *21*, *23*), although differences in cellular context and immune composition are also likely to contribute.

These findings have therapeutic implications when the same immune pathway contributes to both beneficial and pathogenic responses across tissues, as in ICIM, where activated CD8⁺ T cells mediate antitumor immunity but also drive cardiac tissue injury (*7*, *9*). Differences in tissue oxygenation may provide an opportunity to separate these competing outcomes: CXCR3 perturbation suppressed pathogenic cardiac immunity while enhancing antitumor immunity *in vivo*. Importantly, our findings suggest that tissue-selective immunomodulation may not require the therapeutic target itself to be tissue restricted; local physiological environments may provide an alternative means of achieving tissue-selective biological effects. Exploiting such environment-dependent responses may provide a broader strategy for separating therapeutic immunity from immune-mediated tissue injury.

## Acknowledgments

We thank Dr. Nathanael S. Gray for his valuable advice and insightful discussions.

## Author contributions

Conceptualization: YS, HZ

Methodology: YS, MRV, MKL, SC, WZ, NSW, TS, NL, RS, DY, YVH, HAS, LL, LCL, XY, MS, AK, HZ

Investigation: YS, MRV, MKL, SC, WZ, NSW, TS, NL, RS, DY, YVH

Formal analysis: YS, MRV, SC, WZ, MS, AK, HZ

Visualization: YS, MRV, MKL, SC, WZ, XQ

Resources: JWN, RMW, MM, KJL, GJB, EEG, PA, MS, AK, HZ

Funding acquisition: YS, PA, AK, HZ

Project administration: YS, PA, MS, AK, HZ

Supervision: JWN, RMW, MM, KJL, EEG, PA, AK, HZ

Writing – original draft: YS, HZ

Writing – review & editing: YS, MRV, MKL, SC, WZ, NSW, TS, NL, RS, DY, YVH, HAS, LL, LCL, XY, XQ, JWN, RMW, MM, KJL, GJB, EEG, PA, MS, AK, HZ

## Data, code, and materials availability

scRNA-seq, scTCR-seq, CITE-seq, and bulk RNA-seq data have been deposited in the Gene Expression Omnibus under accession number GSE337800. All other data needed to evaluate the conclusions are available in the main text or the supplementary materials. Materials generated in this study are available from the corresponding author upon reasonable request.

## Supplementary Materials

Materials and Methods

Figs. S1 to S9

Tables S1 to S7

