## Supplementary material for "CXCR3 modulation enables tissue-selective CD8⁺ T-cell immunity driven by oxygenation": SI

*Corresponding author. Email: hanzhu@stanford.edu.

### Supplementary Materials

#### Materials and Methods

Key resources used in this study, including antibodies, reagents, and pharmacological compounds are listed in **table S3**.

##### ***Experimental models***

###### *Human samples and induced pluripotent stem cell (iPSC) culture*

Peripheral blood samples were obtained from healthy adult donors under protocols approved by the Stanford University Institutional Review Board under IRB #68899 “Molecular Analysis of Cardiovascular Disease”. Written informed consent was obtained from all participants prior to sample collection. PBMCs from the healthy donor used in this study were previously reprogrammed into the human iPSC SCVIi174-A, which has been established and characterized in our previous report (*81*). The human iPSC line SCVIi174-A was maintained on Matrigel (Corning,)-coated tissue culture plates in mTeSR™ Plus medium (STEMCELL Technologies, 100-0276) at 37 °C with 5% $CO_2$. Culture medium was replaced every other day, and cells were passaged at approximately 70-80% confluence every 3-4 days using 0.5 mM EDTA in PBS (Innovative Cell Technologies). Following passaging, 10 $\mu$M Y-27632 (Selleck Chemicals) was added for the first 24 h to enhance cell survival.

###### *Differentiation of iPSC-derived cardiomyocytes (iPSC-CMs)*

Human iPSC-CMs were differentiated from the SCVIi174-A line as previously described (*82*). Briefly, iPSCs were induced toward mesoderm by treatment with 6 $\mu$M of CHIR99021 (Selleck Chemicals, S1263) for 2 days, followed by culture in RPMI 1640 medium supplemented with B-27 Supplement Minus Insulin (Gibco, A1895601) for 24 h. Cells were subsequently treated with 2 $\mu$M Wnt-C59 (Selleck Chemicals, S7037) for 2 days to inhibit Wnt signaling, maintained in RPMI 1640 containing B-27 Supplement Minus Insulin for an additional 2 days, and then cultured in RPMI 1640 supplemented with B-27 Supplement (Gibco, 17504044). Spontaneously beating cardiomyocytes were routinely observed between days 9 and 11 after differentiation. To enrich cardiomyocytes, cells were metabolically purified by culture in glucose-free RPMI 1640 medium (Gibco, 11879020) for one or two rounds as previously described. Following purification, iPSC-CMs routinely achieved a TNNT2-positive purity exceeding 90%. Purified cardiomyocytes were maintained in RPMI 1640 supplemented with B-27 Supplement and were used for subsequent experiments after at least 30 days of differentiation unless otherwise indicated.

###### *iPSC-derived M1 macrophage differentiation*

Human iPSC-derived M1 macrophages were generated from the SCVIi174-A iPSC line using a previously established differentiation protocol (*83*, *84*). Briefly, iPSCs were sequentially differentiated through hematopoietic progenitor and $CD14^+$ monocyte intermediates. iPSC-derived $CD14^+$ monocytes were cultured in X-Vivo™15 medium (Lonza™, 04418Q) supplemented with 80 ng/mL macrophage colony-stimulating factor (M-CSF; Miltenyi Biotec, 130-096-491) for 4 days to generate resting macrophages (M0). M0 macrophages were subsequently polarized into M1 macrophages by stimulation with 100 ng/mL lipopolysaccharide (LPS; Sigma-Aldrich, 437627) and 20 ng/mL interferon-γ (IFNγ; Miltenyi Biotec, 130-096-873) for 48 h. Successful polarization was confirmed by increased expression of CD86, CXCL9, and CXCL10. Unless otherwise indicated, M1 macrophages were used for all subsequent experiments.

##### ***Mice***

Wild-type C57BL/6J mice (JAX stock no. 000664), and *Cxcr3*-deficient mice (B6.129P2-$Cxcr3^{tm1Dgen}$/J; JAX stock no. 005796) on a C57BL/6J background were purchased from The Jackson Laboratory and maintained under specific pathogen-free conditions. Mouse genotypes were confirmed by PCR analysis of genomic DNA isolated from tail biopsies according to the genotyping protocol provided by The Jackson Laboratory (https://www.jax.org/strain/005796). Male mice aged 4-6 weeks were used unless otherwise indicated. Animals were provided ad libitum access to food and water. All animal procedures were approved by the Stanford University Institutional Animal Care and Use Committee (IACUC protocol #34409) and were conducted in accordance with institutional guidelines.

##### ***Cell lines***

###### *Mouse and human $CD8^+$ T-cell isolation, activation, and expansion*

Murine $CD8^+$ T cells were isolated from spleen, heart, or tumor tissues of C57BL/6J mice as indicated in individual experiments. Human peripheral blood mononuclear cells (PBMCs) were isolated from healthy donor blood by density-gradient centrifugation using Ficoll-Paque PLUS (Cytiva, 17-1440-03). Single-cell suspensions from mouse tissues were prepared by mechanical dissociation or enzymatic digestion as appropriate. Murine and human $CD8^+$ T cells were purified using the Mouse $CD8a^+$ T Cell Isolation Kit (Miltenyi Biotec, 130-104-075) or Human $CD8^+$ T Cell Isolation Kit (Miltenyi Biotec, 130-096-495), respectively, according to the manufacturer's instructions. Unless otherwise indicated, freshly isolated murine $CD8^+$ T cells were used immediately for downstream experiments.

For activation and expansion, purified mouse or human $CD8^+$ T cells were seeded at $5 \times 10^5$ cells per well in 24-well tissue culture plates containing 500 $\mu$L T-cell medium prepared as previously described (*16*, *85*). Plates were coated with species-matched anti-CD3 antibody (1 $\mu$g/mL) for 1 h at 37°C, washed once with PBS, and cells were subsequently seeded. On day 0, cultures were supplemented with species-matched recombinant IL-2 (50 U/mL), recombinant IL-12 (10 ng/mL), soluble anti-CD28 antibody (3 $\mu$g/mL), and anti-IL-4 antibody (0.5 $\mu$g/mL) (all reagents are listed in **table S3**). On day 1, IL-2 was increased to 100 U/mL. On day 3, cells were washed once and cultured in fresh T-cell medium containing IL-2 (100 U/mL) only. Thereafter, fresh T-cell medium supplemented with IL-2 (100 U/mL) alone was replenished every 2-3 days until day 7. Expanded $CD8^+$ T cells were used for oxygen modulation, CXCR3 inhibition, Seahorse metabolic analyses, immunoblotting, flow cytometry, RNA sequencing, and cardiomyocyte/tumor cells co-culture experiments, as indicated.

##### ***B16F1 melanoma cell culture***

The murine melanoma cell line B16F1 was kindly provided by the Dr. Edward Graves Laboratory (Department of Radiation Oncology, Stanford University). Cells were maintained in RPMI 1640 medium (Gibco) supplemented with 10% fetal bovine serum (FBS; Gibco, 10099-141) and 1% penicillin-streptomycin (Gibco, 15140-122) at 37 °C in a humidified incubator with 5% $CO_2$. Cells were passaged every 2-3 days and used for experiments during logarithmic growth.

#### **Experimental procedures**

##### ***Melanoma-bearing murine model of immune checkpoint inhibitor-associated myocarditis (ICIM)***

To simultaneously evaluate ICIM and antitumor immunity, a melanoma-bearing mouse model was established as follows. Wild-type or *Cxcr3*-deficient C57BL/6J mice (4-6 weeks old) were subcutaneously inoculated in the right flank with $2 \times 10^5$ B16F1 melanoma cells suspended in 100

$\mu$L sterile PBS. Tumor growth was monitored every 2-3 days using digital calipers, and tumor volume was calculated using the formula: volume = (length × $width^2$)/2.

When tumors reached approximately 100 $mm^3$, mice were randomly assigned to the indicated treatment groups. Immune checkpoint blockade was induced by intraperitoneal administration of anti-mouse PD-1 antibody (clone RMP1-14; Bio X Cell, BE0146) and anti-mouse CTLA-4 antibody (clone 9D9; Bio X Cell, BE0164) at 30 mg/kg every other day. Control mice received the corresponding isotype-matched IgG antibodies (rat IgG2a isotype control, clone 2A3, Bio X Cell, BE0089; mouse IgG2b isotype control, clone MPC-11, Bio X Cell, BE0086) using the same dosing regimen. For pharmacological intervention, a vehicle solution consisting of 5% dimethyl sulfoxide (DMSO), 5% Tween-80, and 90% phosphate-buffered saline (PBS) was freshly prepared before each administration. ACT-777991 (MedChemExpress) was dissolved in vehicle and administered by oral gavage at 40 mg/kg once daily (200 $\mu$L per mouse). Vehicle-treated mice received an equal volume (200 $\mu$L) of vehicle alone by oral gavage according to the same schedule. Where indicated, dexamethasone (MedChemExpress) was prepared in the same vehicle and administered by intraperitoneal injection at 1 mg/kg once daily throughout the treatment period.

Peripheral blood was collected at the indicated time points for measurement of serum cardiac troponin I (cTnI). Independent cohorts of mice were euthanized at baseline, 1 week, or 2 weeks following initiation of immune checkpoint blockade. At the indicated endpoints, cardiac, tumor, splenic, and peripheral blood samples were collected for downstream histological, immunological, flow cytometric, molecular, and single-cell analyses as indicated throughout the study.

#### *Ex vivo* $CD8^+$ T-cell culture and experimental treatments

Except where specifically indicated, both purified murine and human $CD8^+$ T cells were expanded *ex vivo* before downstream experiments to obtain sufficient cell numbers for functional, molecular, and metabolic analyses. For the time-course analysis of IFN-γ production shown in **Fig. 6A**, freshly isolated murine $CD8^+$ T cells were activated according to the protocol described above and cultured continuously under the indicated oxygen conditions (21% or 3% $O_2$). Cells were harvested after 1, 2, 3, or 4 days of activation for intracellular IFN-γ staining by flow cytometry. For the tissue-specific oxygen adaptation experiment shown in **fig. S8F**, freshly isolated murine $CD8^+$ T cells isolated from the heart or tumor were activated for 48 h under the indicated oxygen conditions corresponding to heart-like (5% $O_2$) or tumor-like (1% $O_2$) environments before intracellular IFN-γ expression was measured. Oxygen conditioning was performed using a Hypoxia Incubator Chamber (STEMCELL Technologies, 27310). Unless otherwise indicated, no more than two culture plates were placed in each chamber. The chamber was flushed for 5 min with certified premixed gas containing the indicated oxygen concentration (1%, 3%, or 5% $O_2$), 5% $CO_2$, and balance $N_2$, sealed, and maintained at 37 °C in a humidified incubator. During prolonged incubations, the chamber was reflushed with the corresponding gas mixture every 6 h using the same procedure.

For experiments that did not involve oxygen modulation, including the cardiomyocyte co-culture assays shown in **Fig. 2C**, and the transwell migration assays shown in **fig. S6L**, $CD8^+$ T cells were activated and expanded for 7 days as described above and directly subjected to the indicated downstream assays without additional oxygen conditioning. Unless otherwise indicated, purified mouse or human $CD8^+$ T cells were activated and expanded for 7 days as described above, followed by a 12-h resting period in T-cell medium containing 1% fetal bovine serum without IL-2. Rested cells were subsequently transferred into fresh T-cell medium supplemented with IL-2 (100 U/mL) and cultured under the indicated oxygen conditions before downstream analyses. Cells were maintained under the indicated oxygen conditions for 48 h, then immediately processed for Seahorse metabolic assays, immunoblotting, flow cytometry, quantitative PCR, or bulk RNA sequencing experiments while maintaining the corresponding oxygen conditions throughout the assay.

For pathway interrogation experiments, rested $CD8^+$ T cells were cultured under the indicated oxygen conditions in T-cell medium containing IL-2 (100 U/mL) and pretreated for 30 min with the indicated pharmacological inhibitors before stimulation with CXCL9 (PeproTech, 150 ng/mL) and CXCL10 (PeproTech, 100 ng/mL), unless otherwise specified. The HIF1α inhibitor PX-478 (MedChemExpress, HY-10231) was used at 10 $\mu$M, the mTORC1 inhibitor Rapamycin (MedChemExpress, HY-10219) at 5 $\mu$M, the MYC degrader 1 (MedChemExpress, HY-162318) at 100 nM, 2-deoxy-D-glucose (2-DG; MedChemExpress, HY-13966) at 5 mM, and sodium acetate (Sigma-Aldrich, S8750) at 20 mM, as indicated (*63*, *68*, *86*, *87*). Unless otherwise specified, all pharmacological compounds remained present throughout the subsequent culture period. ACT-777991, PX-478, and Rapamycin were prepared in dimethyl sulfoxide (DMSO), whereas 2-DG and sodium acetate were prepared in sterile phosphate-buffered saline (PBS). Corresponding vehicle controls were included for each pharmacological experiment.

##### ***Serum cardiac troponin I (cTnI) measurement (ELISA)***

Peripheral blood was collected from live mice via the facial vein into heparinized microcentrifuge tubes at the indicated time points. Blood samples were centrifuged at 1,000 × g for 15 min at 4 °C to obtain plasma, which was aliquoted and stored at -80 °C until analysis. Plasma cTnI concentrations were measured using a Mouse Cardiac Troponin-I ELISA Kit (Life Diagnostics, CTNI-1-US) according to the manufacturer's instructions. cTnI concentrations below the assay's limit of detection were plotted as 0 ng/mL.

##### ***Histopathology and quantification of myocardial inflammation***

Histological processing and quantification of myocardial inflammation were performed as previously described. Briefly, Heart tissues were harvested at the indicated experimental time points, fixed overnight at 4°C in 4% paraformaldehyde (Electron Microscopy Sciences, 50-980-487), and submitted to the Stanford Animal Diagnostic Laboratory Histo-Tec Laboratory for paraffin embedding, sectioning, and hematoxylin and eosin (H&E) staining. Serial sections (5 $\mu$m) were collected at 360 $\mu$m intervals throughout the heart. Whole-slide images were acquired using a Keyence BZ-X800 microscope (Keyence). For quantitative analysis of myocardial inflammation, three non-overlapping fields representing the anterior, septal, and inferolateral ventricular walls were selected from each heart using a standardized sampling strategy and imaged at ×20 magnification to be quantified either manually or in an automated fashion via a script written for ImageJ 1.54g (*16*). The total area occupied by hematoxylin-positive inflammatory nuclei was quantified and normalized to the total myocardial area. A predefined correction factor was applied to subtract the contribution of resident cardiomyocyte nuclei from the measured hematoxylin-positive area. The resulting value was reported as % myocarditis area. Quantitative values from the three fields were averaged to generate one value for each biological sample. Image acquisition and quantitative analyses were performed in a blinded manner with respect to treatment group and genotype.

##### ***Immunofluorescence staining and image quantification***

Paraffin-embedded heart sections (5 $\mu$m) were deparaffinized in xylene, rehydrated through a graded ethanol series, and subjected to heat-induced antigen retrieval in 10 mM sodium citrate buffer (pH 6.0; Sigma-Aldrich, C8532) at 95 °C for 20 min. After cooling to room temperature, sections were washed with PBS and blocked for 30 min at room temperature using 5% bovine serum albumin (BSA) containing 0.2% Tween-20 (Sigma-Aldrich, 11332465001) in PBS. Sections were incubated overnight at 4 °C with mouse anti-cardiac troponin T antibody (Invitrogen, MA5-12960, 1:200) and rabbit anti-cleaved caspase-3 antibody (Cell Signaling Technology, 9661, 1:300). After washed three times with PBS (5 min each), sections were incubated with Alexa Fluor 647-conjugated goat anti-mouse IgG (Invitrogen, A-21235, 1:500) and Alexa Fluor 488-conjugated goat anti-rabbit IgG (Invitrogen, A-11008, 1:500) for 1 h at room temperature. Nuclei were counterstained with DAPI. After three additional PBS washes, sections were mounted using ProLong Gold Antifade Mountant (Thermo Fisher Scientific, P36934). Fluorescence images were acquired using a Keyence BZ-X800 fluorescence microscope (Keyence). Unless otherwise indicated, identical microscope settings, exposure times, and image-processing parameters were applied to all samples within each experiment. Image analysis was performed using ImageJ 1.54g. Marker-specific quantification was performed using custom ImageJ scripts adapted for each assay as previously described for automated ImageJ-based fluorescence image analysis (*88*).

##### *Flow cytometry*

Single-cell suspensions were prepared as described above. Cells were first stained with Zombie Aqua™ Fixable Viability Kit (BioLegend) according to the manufacturer's instructions, followed by TruStain FcX™ PLUS (anti-mouse CD16/32) Antibody (BioLegend) for 10 min on ice. For surface staining, cells were incubated with fluorochrome-conjugated antibody cocktails diluted in DPBS containing 2% (w/v) BSA for 30 min on ice in the dark. For intracellular staining, cells were stimulated for 4-5 h with phorbol 12-myristate 13-acetate (PMA, 50 ng/mL; Sigma) and ionomycin (1 μM; Sigma) in the presence of monensin (BioLegend, 420701). Cells were then stained with surface antibodies, fixed and permeabilized using the BD Cytofix/Cytoperm™ Fixation/Permeabilization Kit (BD Biosciences) according to the manufacturer's instructions, and subsequently stained with intracellular antibodies. Flow cytometric data were acquired on a NovoCyte Quanteon Flow Cytometer (Agilent Technologies) and analyzed using FlowJo software (version 10.4.0). All antibodies used for flow cytometry are listed in **table S3**.

##### *In vitro mouse cardiomyocyte apoptosis assay*

Primary neonatal mouse cardiomyocytes were isolated from 1- to 3-day-old C57BL/6J mice using the Pierce™ Primary Cardiomyocyte Isolation Kit (Thermo Fisher Scientific) according to the manufacturer's instructions. Cardiomyocytes ($5 \times 10^5$ cells) were cultured for 5 days before coculture with expanded $CD8^+$ T cells ($2 \times 10^5$ cells) in a 24-well plate. $CD8^+$ T cells were isolated from the hearts of WT or $Cxcr3^{-/-}$ mice and expanded as described above. Cardiomyocytes were cocultured with WT or $Cxcr3^{-/-}$ $CD8^+$ T cells ($2 \times 10^5$ cells) for 24 h. Where indicated, ACT-777991 (20 $\mu$M) or vehicle (DMSO) was added directly to the WT $CD8^+$ T cell-cardiomyocyte coculture throughout the 24 h incubation. Following coculture, apoptosis of cardiac troponin $T^+CD45^-$ cardiomyocytes was quantified by flow cytometry after staining with Zombie Aqua viability dye, anti-CD45 antibody, Alexa Fluor 647-conjugated anti-cardiac troponin T antibody, and Alexa Fluor 488-conjugated anti-phosphatidylserine antibody.

##### *Generation of CXCR3-deficient human $CD8^+$ T cells using lentiviral CRISPR-Cas9*

A single guide RNA (sgRNA) targeting human CXCR3 (5′-GTGGGAAGTTGTATTGGCAG-3) was designed to direct Cas9 cleavage within the CXCR3 coding sequence. The guide oligo duplex was cloned into the lentiCRISPRv2 puro (Addgene, 98290), which co-expresses *Streptococcus* *pyogenes* Cas9 and a puromycin-resistance cassette, by BsmBI (Esp3I) Golden Gate assembly into the U6-driven sgRNA scaffold. Correct insertion of the sgRNA protospacer and plasmid integrity were confirmed by whole-plasmid nanopore sequencing (Plasmidsaurus). LentiCRISPRv2-puro-control sgRNA plasmid was prepared in the same fashion using a non-targeting control sequence (5’- AAAAAGCTTCCGCCTGATGG-3’) (*89*). Lenti-X 293T cells (Takara, 632180) were maintained in DMEM supplemented with 10% FBS and 1% penicillin/streptomycin at 37 °C, 5% $CO_2$, and passaged at sub-confluence. For packaging, cells were seeded to ~70-80% confluence and co-transfected with the transfer plasmid (lentiCRISPRv2-puro-sgCXCR3), the VSV-G envelope plasmid pMD2.G (Addgene, 12259), and the packaging plasmid psPAX2 (Addgene, 12260) at a ratio of 4:1:3 transfer:pMD2.G:psPAX2 using FuGENE6 transfection reagent (Promega, E2692) at a 3:1reagent-to-DNA ratio, per the manufacturer's protocol. Medium was replaced 18 h post-transfection. Viral supernatants were harvested at 48 h and 72 h and combined, cleared of cellular debris by centrifugation at 2,100x g and passage through a 0.45 $\mu$m polyethersulfone filter, and concentrated with Lenti-X Concentrator (Takara, 631232) according to the manufacturer's instructions. Concentrated virus was resuspended in 1% BSA/PBS, and either used immediately or aliquoted and stored at -80 °C. Primary human $CD8^+$ T cells were isolated and expanded as described above. Activated $CD8^+$ T cells were transduced with concentrated CRISPRv2-puro-sgCXCR3 lentivirus at a multiplicity of infection (MOI) of 5 in the presence of 8 $\mu$g/mL polybrene (MilliporeSigma, TR-1003), and spinoculated at 800x g for 60 min at 32 °C. At 72 h post-transduction, transduced cells were selected with puromycin (MilliporeSigma, P7255), at 10 $\mu$g/mL for 2 days, with an untransduced well included as a kill control to confirm complete selection. Surviving (edited) $CD8^+$ T cells were expanded in IL-2-containing medium, with medium refreshed every 2-3 days, and maintained below $1 \times 10^6$ cells/mL. Loss of surface CXCR3 expression was evaluated by flow cytometry using a fluorochrome-conjugated anti-human CXCR3 antibody (Biolegend). Viable $CD3^+CD8^+$ T cells were identified after exclusion of doublets and dead cells, and the proportion and fluorescence intensity of CXCR3-expressing cells were compared between control sgRNA- and CXCR3 sgRNA-transduced groups. Unless otherwise indicated, these edited cells are referred to as CXCR3-deficient $CD8^+$ T cells throughout the manuscript.

##### ***In vitro iPSC-cardiomyocyte apoptosis assay***

Human iPSC-derived cardiomyocytes (iPSC-CMs) were differentiated and maintained as described above. WT or *CXCR3*-deficient $CD8^+$ T cells ($2 \times 10^5$ cells) were cocultured with iPSC-CMs ($2 \times 10^5$ cells) for 24 h under the indicated experimental conditions in a 24-well plate. Where indicated, ACT-777991 (20 $\mu$M) or vehicle (DMSO) was added directly to the coculture throughout the 24 h incubation. Following coculture, apoptosis of cardiac troponin $T^+CD45^-$ iPSC-CMs was quantified by flow cytometry after staining with Zombie Aqua viability dye, anti-CD45 antibody, anti-cardiac troponin T antibody, and Alexa Fluor 488-conjugated anti-phosphatidylserine antibody.

##### ***CXCR3 receptor internalization assay***

To evaluate inhibition of CXCL10-induced CXCR3 internalization by ACT-777991, purified mouse $CD8^+$ T cells were activated and expanded for 7 days as described above and were used immediately without a resting period. ACT-777991 was serially diluted to final concentrations of 0.04, 0.20, 1.00, 5.00, 25.00, 125.00, 625.00, and 3,125.00 nM. Serial dilutions of ACT-777991 were mixed with recombinant mouse CXCL10 (final concentration, 9 nM) immediately before addition to $CD8^+$ T cells (*28*). $CD8^+$ T cells were incubated with the ACT-777991/CXCL10 mixture for 30 min at 37°C to allow ligand-induced CXCR3 internalization. The reaction was terminated by immediately transferring the cells onto ice. Cells were washed with ice-cold PBS containing 0.5% BSA and stained on ice with fluorophore-conjugated antibodies against mouse CD8 and surface CXCR3 according to the flow cytometry methods described above. The percentage inhibition of CXCR3 internalization was calculated by normalizing surface CXCR3 expression to the unstimulated and CXCL10-stimulated control groups. Concentration-response curves were fitted in GraphPad Prism 10.2.3 (GraphPad Software) using a three-parameter log(inhibitor) versus response nonlinear regression model, and $IC_{50}$ values were calculated from the fitted curves. The reported $IC_{50}$ represents the mean value obtained from two independent concentration-response experiments.

##### ***Tumor cell apoptosis co-culture assay***

For tumor cell apoptosis assays, purified mouse $CD8^+$ T cells were activated and expanded for 7 days as described above. For pharmacological CXCR3 inhibition experiments, expanded $CD8^+$ T cells were treated with ACT-777991 (20 $\mu$M) or vehicle (DMSO) for 24 h. Cells were then washed twice with fresh medium to remove residual compound before co-culture with B16F1 melanoma cells, thereby excluding any direct effect of ACT-777991 on tumor cells. For experiments examining the effects of oxygen tension, expanded WT or $Cxcr3^{-/-}$ $CD8^+$ T cells were first rested for 24 h in T-cell medium containing 1% FBS without IL-2, followed by culture for 48 h under the indicated oxygen conditions (21% or 3% $O_2$ for mechanistic studies, or 5% or 1% $O_2$ for tissue oxygenation experiments) in T-cell medium supplemented with IL-2 (100 U/mL). For co-culture, B16F1 melanoma cells were seeded at $1 \times 10^5$ cells per well in 24-well plates and allowed to adhere overnight. $CD8^+$ T cells were then added at $2 \times 10^5$ cells per well and co-cultured for 24 h. For oxygen-conditioning experiments, co-culture was performed while maintaining the corresponding oxygen conditions throughout the assay. After co-culture, cells were harvested and stained with Annexin V-FITC and propidium iodide (PI) using the Annexin V Apoptosis Detection Kit (Thermo Fisher Scientific) according to the manufacturer's instructions. Tumor cell apoptosis was quantified by flow cytometry after gating on $CD45^-$ tumor cells to exclude $CD8^+$ T cells. Early and late apoptotic B16F1 cells (Annexin $V^+$) were combined and reported as the percentage of apoptotic tumor cells.

##### ***Macrophage-mediated $CD8^+$ T-cell migration assay***

Mouse and human $CD8^+$ T-cell migration was assessed using 96-well Transwell permeable supports (Corning HTS Transwell®, 5.0 $\mu$m pore polycarbonate membrane, 3387). For murine migration assays, purified mouse $CD8^+$ T cells were activated and expanded for 7 days as described above and then treated with ACT-777991 (20 $\mu$M) or vehicle (DMSO) for 24 h. Macrophages were isolated from the heart or heart-draining mediastinal lymph nodes of C57BL/6J mice and seeded into the lower chambers of 96-well Transwell plates at $3 \times 10^5$ cells per well in 100 $\mu$L of macrophage culture medium. ACT-777991- or vehicle-treated $CD8^+$ T cells were washed once with fresh medium and added to the upper chamber ($1 \times 10^5$ cells in 100 $\mu$L). Cells were co-incubated for 45 min at 37°C. Following incubation, cells in the lower chamber were collected and analyzed by flow cytometry. The absolute numbers of migrated $CD8^+$ T cells and $CXCR3^+CD8^+$ T cells were quantified. For human migration assays, iPSC-derived macrophages were generated as described above and seeded into the lower chambers at $1 \times 10^5$ cells per well in 100 $\mu$L of macrophage culture medium. Wild-type or *CXCR3*-deficient human $CD8^+$ T cells were added to the upper chamber at $3 \times 10^5$ cells per well in 100 $\mu$L. Cells were co-incubated for 45 min at 37°C, after which cells in the lower chamber were collected and analyzed by flow cytometry. The absolute number of migrated human $CD8^+$ T cells was quantified and compared between the wild-type and *CXCR3*-deficient groups.

##### *Pimonidazole hypoxia staining*

To assess tissue hypoxia *in vivo*, melanoma-bearing C57BL/6J mice were injected intraperitoneally with pimonidazole hydrochloride (Hypoxyprobe™, Hypoxyprobe Inc., HP1-100Kit) at 60 mg/kg for 60 min before euthanasia. Hearts and tumors were collected immediately after sacrifice, fixed overnight in 4% paraformaldehyde at 4°C, embedded in paraffin, and sectioned at 5 $\mu$m thickness. Paraffin sections were deparaffinized, rehydrated, and subjected to heat-induced antigen retrieval in citrate buffer (10 mM sodium citrate, pH 6.0). After blocking with 5% bovine serum albumin (BSA) for 1 h at room temperature, sections were incubated with the FITC-conjugated mouse monoclonal anti-pimonidazole antibody provided in the Hypoxyprobe™-1 Plus Kit according to the manufacturer's instructions. Sections were counterstained with DAPI and imaged using a Keyence BZ-X810 fluorescence microscope under identical acquisition settings. Pimonidazole-positive areas were quantified using ImageJ (NIH) with a uniform threshold and normalized to the total tissue area.

##### *Western blotting*

Mouse $CD8^+$ T cells were activated and expanded for 7 days and subsequently rested for 12 h in T-cell medium containing 1% fetal bovine serum without IL-2, as described above. For analysis of PI3K-AKT-mTORC1 signaling downstream of CXCR3, rested $CD8^+$ T cells were pretreated with ACT-777991 (20 $\mu$M) or vehicle (DMSO) for 30 min, followed by stimulation with recombinant mouse CXCL9 and CXCL10, each at 5 μg/mL, for 90 min. These higher chemokine concentrations were used specifically for signaling analyses and were consistent with the protocol established in our previous study (*16*). Cells were immediately placed on ice, washed with ice-cold PBS, and collected for protein extraction. For analysis of HIF1α signaling and glycolytic protein expression, rested WT and $Cxcr3^{-/-}$ $CD8^+$ T cells were transferred into fresh T-cell medium containing IL-2 (100 U/mL) and cultured under oxygen-rich (21% $O_2$) or oxygen-restricted (3% $O_2$) conditions for 48 h before protein extraction. Cells were lysed in RIPA Lysis and Extraction Buffer (Thermo Fisher Scientific, 89901) supplemented with Halt Protease Inhibitor Cocktail (100×) (Thermo Fisher Scientific, 78430). Protein concentrations were determined using the Pierce Dilution-Free Rapid Gold BCA Protein Assay (Thermo Fisher Scientific, A55860). Equal amounts of protein (50 $\mu$g per lane) were separated by SDS-PAGE and transferred onto 0.45 μm PVDF membranes (Thermo Fisher Scientific, PI88518). Membranes were blocked for 1 h at room temperature and incubated overnight at 4°C with the indicated primary antibodies listed in **table S3**. After washing, membranes were incubated with HRP-conjugated secondary antibodies for 1 h at room temperature. Protein bands were visualized using Pierce™ ECL Western Blotting Substrate (Thermo Fisher Scientific, 32106) or SuperSignal™ West Pico PLUS Chemiluminescent Substrate (Thermo Fisher Scientific, PI34577), as appropriate, and imaged using an Azure cSeries Imaging System (Azure Biosystems) with AzureSpot software v1.8.0.1230. Band intensities were quantified using ImageJ (v1.54g) and normalized to β-actin or the corresponding total protein, as indicated.

##### *RNA isolation and quantitative real-time PCR (qPCR)*

Total RNA was isolated from mouse $CD8^+$ T cells using the RNeasy Mini Kit (QIAGEN) according to the manufacturer's instructions. Purified splenic $CD8^+$ T cells from WT and $Cxcr3^{-/-}$ mice were activated and expanded for 7 days as described above, rested for 12 h in cytokine-free medium, and then cultured under 21% or 3% $O_2$ for 48 h before RNA extraction. RNA concentration and purity were determined using a NanoDrop spectrophotometer (Thermo Fisher Scientific). Complementary DNA (cDNA) was synthesized from 1 $\mu$g total RNA using the

HiScript IV RT SuperMix for qPCR (+gDNA wiper) (Vazyme) according to the manufacturer's protocol. Quantitative real-time PCR (qPCR) was performed using Taq Pro Universal SYBR qPCR Master Mix (Vazyme) on a QuantStudio™ 7 Flex Real-Time PCR System (Thermo Fisher Scientific). Relative gene expression was calculated using the comparative Ct ($2^{-\Delta\Delta Ct}$) method with β-actin as the endogenous reference gene. Genes analyzed included *Hif1α*, *Hif2α*, *Myc*, *Glut1* (*Slc2a1*), *Hk2*, *Gpi1*, *Pfkfb1*, *Pfkfb3*, *Pfkl*, *Tpi1*, *Pgk1*, *Pkl*, *Pgam1*, *Eno1*, *Pkm2*, *Ldha*, and *Mct4* (*Slc16a3*). Primer sequences used for quantitative PCR are provided in **table S4**.

##### *Seahorse extracellular flux analysis*

Purified splenic $CD8^+$ T cells from WT and $Cxcr3^{-/-}$ mice were activated and expanded for 7 days as described above, rested for 12 h in T-cell medium containing 1% fetal bovine serum without IL-2, and subsequently cultured under 21% or 3% $O_2$ for 48 h in T-cell medium supplemented with IL-2 (100 U/mL). Cells were then collected for extracellular flux analysis. Mitochondrial respiration was assessed using the Seahorse XF Cell Mito Stress Test. $CD8^+$ T cells were plated at $2 \times 10^5$ cells per well in Cell-Tak-coated Seahorse XF microplates and equilibrated in Seahorse XF RPMI-1640 assay medium at 37°C in a non-$CO_2$ incubator for approximately 60 min before measurement. Oxygen consumption rate (OCR) was recorded under basal conditions and following sequential injection of oligomycin (1.0 *μ*M), FCCP (1.5 *μ*M), and rotenone (100 nM)/antimycin A (1.0 *μ*M). Extracellular acidification rate (ECAR) was measured using the Seahorse XF Glycolysis Stress Test as a proxy for glycolytic function. Cells were equilibrated in glucose-free Seahorse XF assay medium containing 2 mM glutamine before measurement. ECAR was recorded under basal conditions and following sequential injection of glucose (10 mM), oligomycin (1.0 *μ*M), and 2-DG (50 mM). OCR and ECAR measurements were acquired using a Seahorse XFe96 Analyzer (Agilent Technologies) and analyzed using Wave 2.6.4 (Agilent Technologies). Source data from the Seahorse XF Cell Mito Stress Test and Glycolysis Stress Test are provided in **table S5** and **S6**.

##### *Molecular docking*

Molecular docking was performed using the crystal structure of mouse CXCR3 in complex with ACT-777991 (PDB: 8K2W) (*90*). Protein preparation and ligand preparation were performed using the Protein Preparation Wizard and LigPrep modules in the Schrödinger Suite 2023-3 (Maestro, Schrödinger LLC). Docking calculations were carried out using Glide in Standard Precision (SP) mode with default parameters. The top-ranked binding pose was selected for visualization and structural analysis using PyMOL version 2.6.0 (Schrödinger LLC).

##### *Bulk RNA sequencing of human $CD8^+$ T cells*

Peripheral blood $CD8^+$ T cells were isolated from healthy donors and expanded *ex vivo* for 7 days as described above. Cells were then rested for 12 h in cytokine-free T-cell medium containing 1% fetal bovine serum without IL-2. Following the rest period, cells were transferred to either 21% $O_2$ or 3% $O_2$ and treated with ACT-777991 (20 *μ*M) or an equivalent volume of vehicle (DMSO). After 30 min, CXCL9 (PeproTech, 150 ng/mL) and CXCL10 (PeproTech, 100 ng/mL) were added, and cells were maintained under the designated oxygen conditions for 48 h in T-cell medium supplemented with IL-2 (100 U/mL). Total RNA was extracted using the miRNeasy Micro Kit (QIAGEN). RNA quality was evaluated before library preparation. Stranded mRNA libraries were prepared and sequenced by Signios Bio (MedGenome Inc.) using the Illumina Stranded mRNA Prep workflow on an Illumina NovaSeq platform to generate paired-end 150-bp reads. Raw sequencing reads were subjected to quality control and adapter trimming using fastp. Clean reads were aligned to the human reference genome (GRCh38) using STAR (*91*), and genelevel expression estimates were generated using RSEM (*92*). Differential gene expression analysis was performed using DESeq2 (*93*). Gene set enrichment analysis (GSEA) was conducted using the clusterProfiler package with Hallmark and Gene Ontology (GO) gene sets obtained from the Molecular Signatures Database (MSigDB) (*94*). Enrichment *P* values were adjusted for multiple hypothesis testing using the Benjamini-Hochberg method. Raw and processed sequencing data have been deposited in the Gene Expression Omnibus (GEO) under accession number GSE337800.

##### ***Single-cell suspension preparation and Library Preparation***

Cryopreserved single-cell suspensions isolated from mouse hearts, tumors, and peripheral blood were removed from liquid nitrogen and thawed rapidly in pre-warmed RPMI-1640 supplemented with 10% FBS by adding 1 mL, 3 mL, 4 mL, 8 mL, and 9 mL media at 30 second intervals. After washing once with PBS, cell suspensions were filtered through 40 $\mu$m cell strainers, and resuspended in PBS containing 1% BSA and incubated with anti-mouse TruStain FcX PLUS (CD16/32) antibody (BioLegend, 156603) for 10 min on ice. 50 $\mu$L of antibody mastermix containing Biolegend TotalSeq-C antibodies for staining (TotalSeq™-C0301 anti-mouse Hashtag 1 Antibody, 155861; TotalSeq™-C0309 anti-mouse Hashtag 9 Antibody, 155877; TotalSeq™-C0303 anti-mouse Hashtag 3 Antibody, 155865; TotalSeq™-C0304 anti-mouse Hashtag 4 Antibody, 155867; TotalSeq™-C0305 anti-mouse Hashtag 5 Antibody, 155869; TotalSeq™-C0306 anti-mouse Hashtag 6 Antibody, 155871; TotalSeq™-C0307 anti-mouse Hashtag 7 Antibody, 155873; TotalSeq™- C0308 anti-mouse Hashtag 8 Antibody, 155875; TotalSeq™-C0073 anti-mouse/human CD44 Antibody, 103063; TotalSeq™-C0112 anti-mouse CD62L Antibody, 104455) at the manufacturer-recommended concentrations were then added to each sample. After incubation for 20 min on ice, cells were washed 2x by resuspending in 1.5 mL PBS + 1% RNase-free BSA (MACS BSA Stock Solution No. 130-091-376) and then 1 mL PBS + 0.1% BSA. 10 $\mu$L of cell suspension was then taken for counting and appropriate volume of PBS + 0.1% BSA was added (200-500 $\mu$L) to aim for final target concentration of 1-1.5 $\times$ $10^6$ cells/mL). Cells were then loaded into Chromium Next GEM Chip K (10x Genomics, PN 2000182), targeting approximately 10,000 cells per sample. Single-cell gene expression, feature barcode (TotalSeq™), and paired T-cell receptor (TCR) libraries were generated using the Chromium Next GEM Single Cell 5′ Reagent Kits v2 (10x Genomics) according to the manufacturer's instructions. Library quality was assessed using an Agilent 2100 Bioanalyzer before sequencing.

##### ***Single-cell RNA sequencing and data analysis***

Libraries were sequenced by Signios Bio (MedGenome Inc.) on an Illumina NovaSeq 6000 platform. Gene expression libraries were sequenced to a target depth of approximately 20,000 paired-end reads per cell, whereas TCR and feature barcode libraries were sequenced to approximately 5,000 paired-end reads per cell. Raw sequencing data were processed using Cell Ranger (v6.0.2, 10x Genomics) with the mm10 reference genome (refdata-gex-mm10-2020-A) to demultiplex the FASTQ reads and generate gene expression matrices, feature barcode counts, and paired TCR clonotype information. Per-sample count matrices were exported from the demultiplexed Seurat objects and processed in Python with Scanpy (*95*). For each sample, mitochondrial (mt-) and ribosomal (Rps/Rpl) gene fractions were computed, cells with fewer than 100 detected genes and genes detected in fewer than 3 cells were removed, and counts were library-size normalized and log1p-transformed. The 2,000 most highly variable genes were selected with the sample of origin as batch key, and batch-corrected integration was performed with scVI, treating sample as the batch covariate and the mitochondrial read fraction and log-transformed total counts as continuous covariates (*96*). A k-nearest-neighbour graph ($k = 20$) was built on the scVI latent space, cells were clustered with the Leiden algorithm (resolution 1.0) (*97*), and a two-dimensional embedding was computed with pyMDE for visualization (*98*). Low-quality and contaminating populations — erythrocytes (Hba/Hbb-high), clusters with high mitochondrial content, and putative doublets co-expressing lineage-exclusive markers — were removed over three iterative rounds of clustering and marker inspection, together with sparse peripheral outliers in the embedding; scVI was then retrained on the cleaned matrix.

Cells were partitioned into major compartments (T, NK, B, myeloid, neutrophil, ECs, and melanoma) on the basis of canonical markers, each compartment was sub-clustered on the shared latent space and further trimmed of residual contaminants. The resulting integrated objects were subsequently imported into Seurat (v5.3.0) in R, with the scVI latent representation and two-dimensional embedding retained as dimensional reductions for downstream analyses (*99*). Cell identities and subpopulation annotations were assigned on the basis of canonical marker expression and cluster-specific transcriptional profiles, followed by manual curation. Differentially expressed genes between experimental groups, tissues, or annotated cell populations were identified in Seurat using the Wilcoxon rank-sum test with Bonferroni correction for multiple comparisons. Gene expression patterns across cell populations and experimental conditions were visualized using feature plots and dot plots generated in Seurat. Gene set enrichment analysis (GSEA) was performed in R using clusterProfiler with Hallmark and Gene Ontology (GO) gene sets obtained from the Molecular Signatures Database (MSigDB) (*94*). Differentiation trajectories were reconstructed for annotated $CD8^+$ T cell subsets with Slingshot (v2.7.0) (*100*) on the two-dimensional embedding using the subset annotations as cluster labels (omega = TRUE, omega_scale = 1.2, stretch = 0); lineages rooted in Naive CD8_1 and in Naive CD8_2 were fitted separately to avoid forcing the two naive compartments onto a common tree, and an independent trajectory rooted in Tprog CD8 cells was fitted for the intratumoural $CD8^+$ subset. Cell-level pseudotime was extracted for each lineage with slingPseudotime. For integration of T-cell receptor (TCR) clonotype information with transcriptional states, filtered V(D)J contig annotations generated by Cell Ranger were matched to the corresponding single-cell transcriptomic data using sample-specific cell barcodes. Clonotype identities were incorporated into the Seurat metadata, enabling visualization and quantification of individual clonotypes across tissues, experimental conditions, and annotated $CD8^+$ T-cell states. Clonal expansion and the distribution of shared and tissue-specific clonotypes were subsequently analyzed in R. Cell-cell communication analyses were performed using CellChat (v2.1.2) (*101*), with annotated cell populations used to infer ligand-receptor communication networks and compare signaling interactions across experimental conditions. Raw and processed sequencing data have been deposited in the GEO under accession number GSE337800.

##### ***Statistical analysis***

Statistical analyses were performed using GraphPad Prism 10.2.3 (GraphPad Software). Data are presented as mean ± SEM unless otherwise indicated. Comparisons between two groups were performed using two-tailed unpaired Welch’s t-test or two-tailed Mann–Whitney test, as appropriate. Comparisons involving multiple groups were performed using one-way ANOVA followed by Dunnett’s multiple-comparisons test, Brown–Forsythe and Welch ANOVA followed by Dunnett’s T3 multiple-comparisons test, or two-way ANOVA followed by Šídák’s multiple-comparisons test, as appropriate. The statistical test used for each analysis and the number of biological replicates (n) are specified in the corresponding figure legends. Statistical significance was defined as $p < 0.05$. Source data underlying the quantitative analyses presented in all main and supplemental fig. are provided in **table S7**.

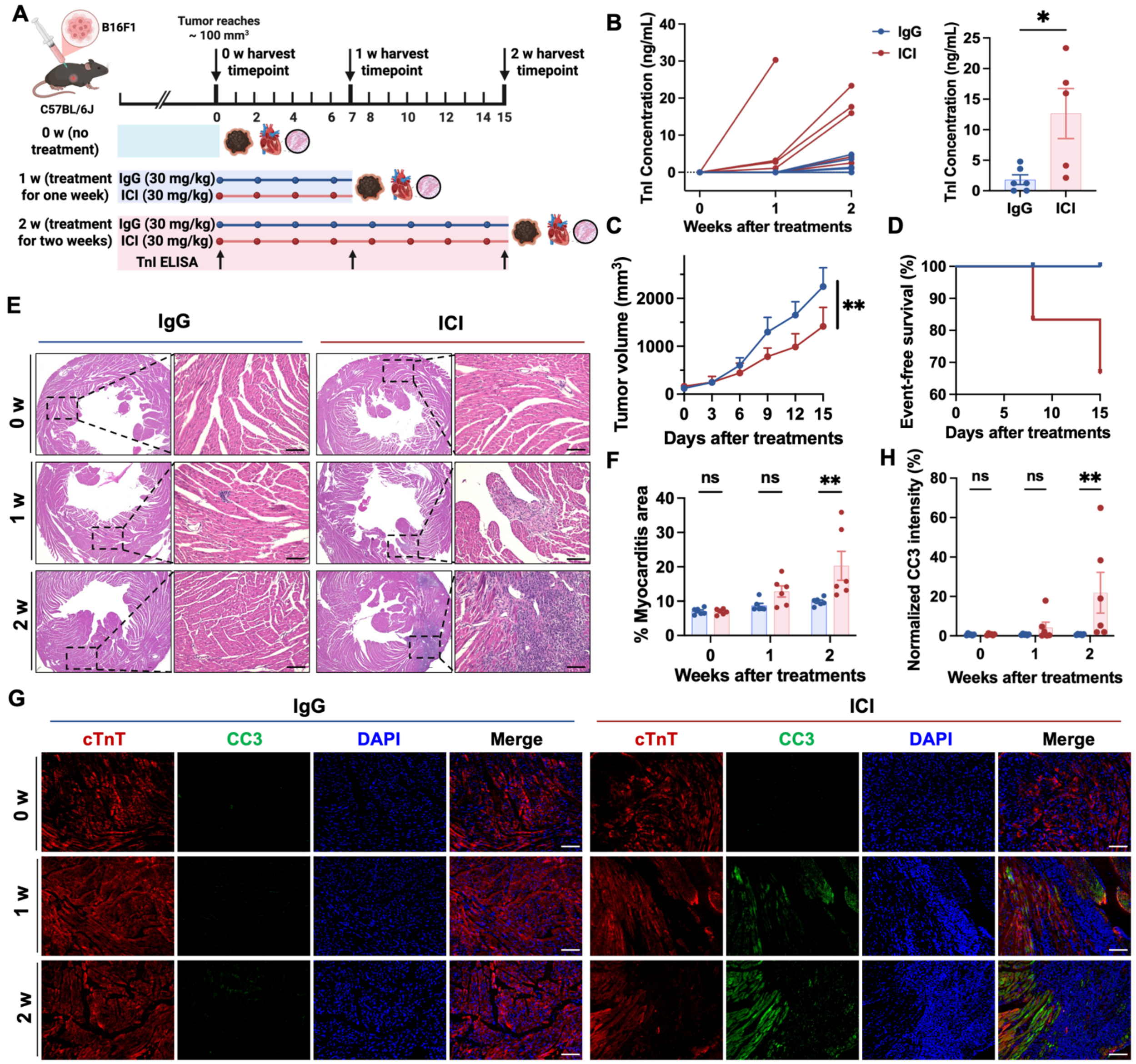



**Fig. S1**. **Establishment and characterization of a B16F1 melanoma-bearing immune checkpoint inhibitor-induced myocarditis (ICIM) model.** (**A**) Experimental design. C57BL/6J mice bearing subcutaneous B16F1 melanomas were treated with IgG control or ICI (anti-programmed cell death protein 1 [PD-1] plus anti-cytotoxic T lymphocyte-associated protein 4 [CTLA-4]). Independent cohorts (n = 6 mice per group at each time point) were harvested at baseline (0 week), and after 1 or 2 weeks of treatment for histological, immunofluorescence, and flow cytometric analyses. Serum cardiac troponin I (cTnI), tumor volume, and myocarditis-free survival were monitored over a 2-week treatment period. Colored dots indicate individual IgG or ICI administrations; arrows beneath the treatment timelines indicate blood collection for serum cTnI measurement. (**B**) Longitudinal (left) and endpoint (right) serum cTnI levels showing progressive cardiac injury during ICI treatment. (**C**) Tumor growth in IgG- and ICI-treated mice over 2 weeks of treatment. (**D**) Event-free survival of IgG- and ICI-treated mice over 2 weeks of treatment. Event-free survival, defined as survival without histologically confirmed myocarditis through day 15. Mice with histologically confirmed myocarditis at day 15, as well as mice that died before day 15 and had histologically confirmed myocarditis, were considered events. (**E**)

Representative hematoxylin and eosin (H&E)-stained cardiac sections at baseline and after 1 or 2 weeks of IgG or ICI treatment. Dashed boxes indicate regions shown at higher magnification. Scale bars, 100 $\mu$m. (**F**) Quantification of myocarditis area in H&E-stained cardiac sections. (**G**) Representative immunofluorescence images of cardiac sections stained for cardiac troponin T (cTnT, red), cleaved caspase-3 (CC3, green), and DAPI (blue) at baseline and after 1 or 2 weeks of IgG or ICI treatment. Scale bars, 100 $\mu$m. (**H**) Quantification of CC3 intensity in cardiomyocytes normalized to the corresponding cardiomyocyte signal. Data are presented as mean ± SEM. Statistical significance was determined using a two-tailed Mann-Whitney test (B), a two-tailed unpaired Welch’s t-test (C), two-way ANOVA followed by Šídák’s multiple comparisons test (F and H). ns, not significant; $*P < 0.05$, $**P < 0.01$.

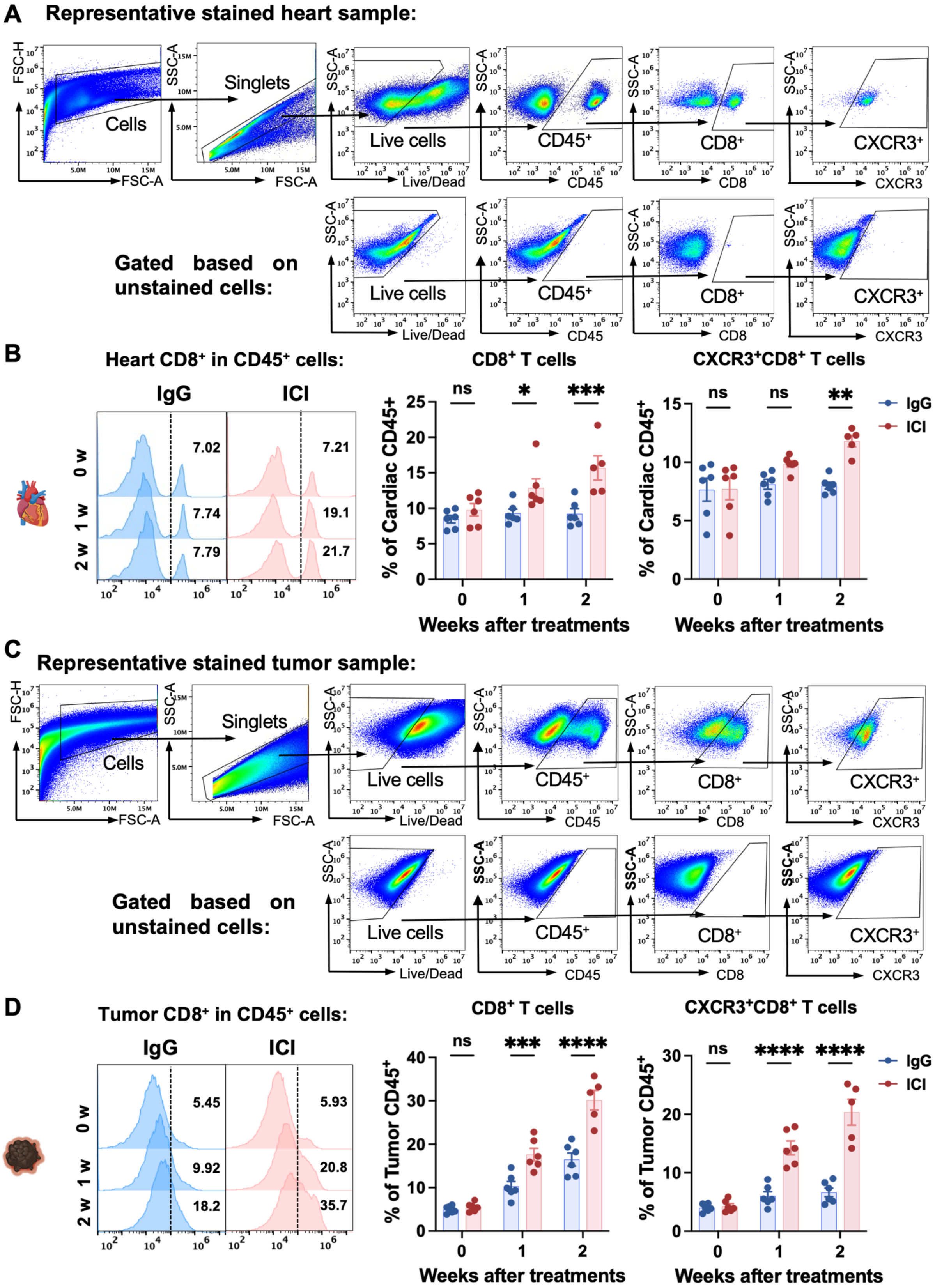


**Fig. S2**. **ICI treatment promotes $CD8^+$ and $CXCR3^+$ $CD8^+$ T-cell accumulation in the heart and tumor.** (**A**) Representative flow cytometry gating strategy for the identification of $CD8^+$ T cells and $CXCR3^+CD8^+$ T cells in cardiac tissue. Cells were sequentially gated on singlets, live cells, $CD45^+$ leukocytes, $CD8^+$ T cells, and $CXCR3^+CD8^+$ T cells. Gates were established using unstained controls as indicated. (**B**) Representative flow cytometry histograms and quantification of cardiac $CD8^+$ T cells and $CXCR3^+$ $CD8^+$ T cells among cardiac $CD45^+$ cells at baseline and after 1 or 2 weeks of IgG or ICI treatment. Numbers indicate the percentages of cells within the indicated gates. (**C**) Representative flow cytometry gating strategy for tumor samples. Cells were gated as in (**A**). (**D**) Representative flow cytometry histograms and quantification of tumor $CD8^+$ T cells and $CXCR3^+$ $CD8^+$ T cells among tumor-infiltrating $CD45^+$ leukocytes at baseline and after 1 or 2 weeks of IgG or ICI treatment. Numbers indicate the percentages of cells within the indicated gates. Data are presented as mean ± SEM. Statistical significance was determined using two-way ANOVA followed by Šídák’s multiple comparisons test (B and D). ns, not significant; $*P < 0.05$, $**P < 0.01$, $***P < 0.001$, $****P < 0.0001$.

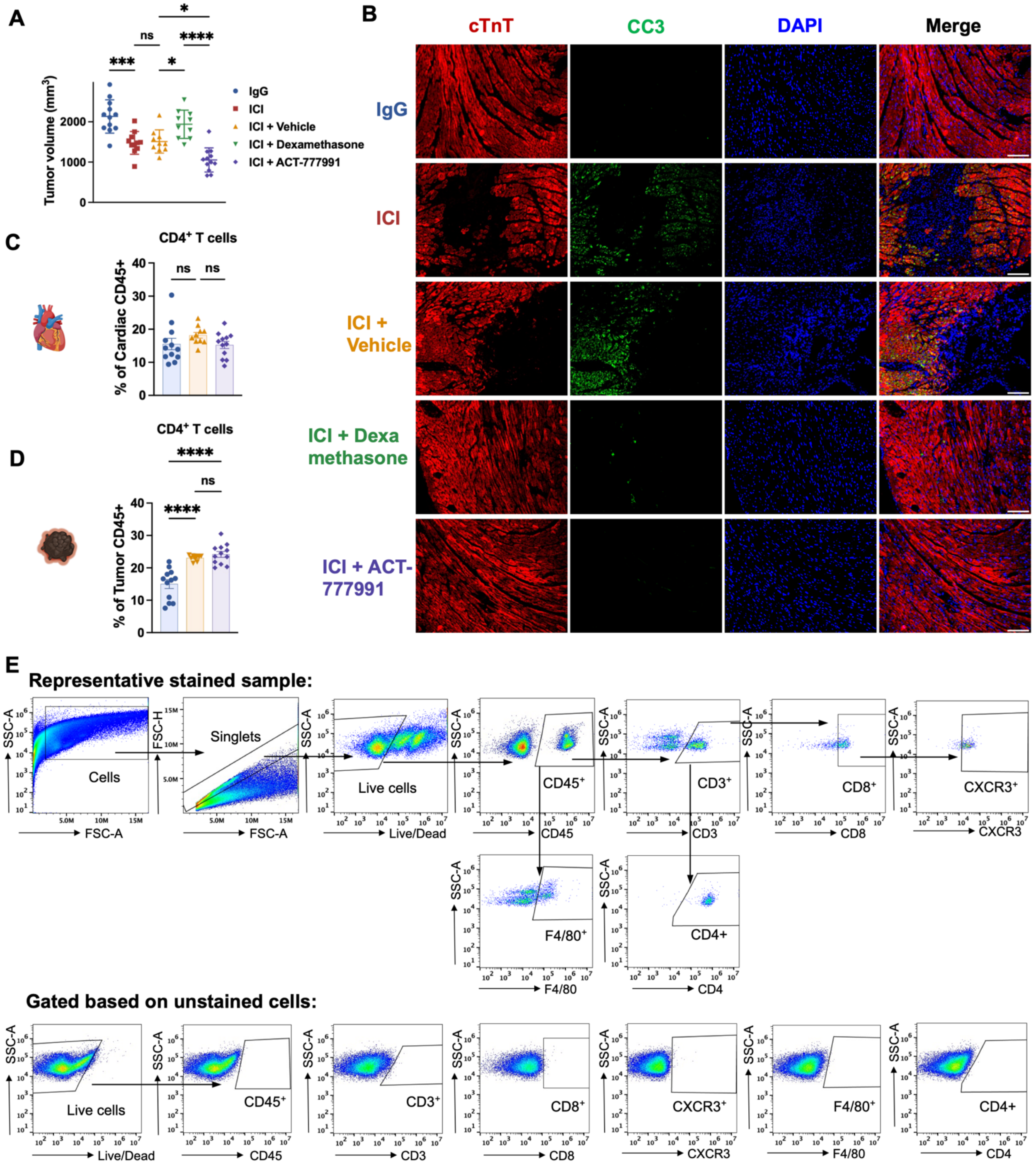


**Fig. S3**. **Pharmacologic CXCR3 blockade attenuates cardiac injury without reducing tumor immune infiltration.** (**A**) Endpoint tumor volumes in the indicated treatment groups at day 15. (**B**) Representative immunofluorescence staining of cTnT (red), CC3 (green), and DAPI (blue) in cardiac tissue from the indicated treatment groups at study endpoint. Scale bars, 100 $\mu$m. (**C and D**) Flow cytometric quantification of $CD4^+$ T cells among cardiac or tumor-infiltrating $CD45^+$ leukocytes at study endpoint. (**E**) Representative flow cytometry gating strategy for the identification of $CD8^+$ T cells, $CXCR3^+CD8^+$ T cells, $F4/80^+$ macrophages, and $CD4^+$ T cells. Unstained controls were used to define positive gates. Data are presented as mean ± SEM. Statistical significance was determined using one-way ANOVA followed by Dunnett’s multiple-comparisons test (A) and Brown-Forsythe and Welch ANOVA followed by Dunnett’s T3 multiple-comparisons test (C and D). ns, not significant; $*P < 0.05$, $***P < 0.001$, $****P < 0.0001$.

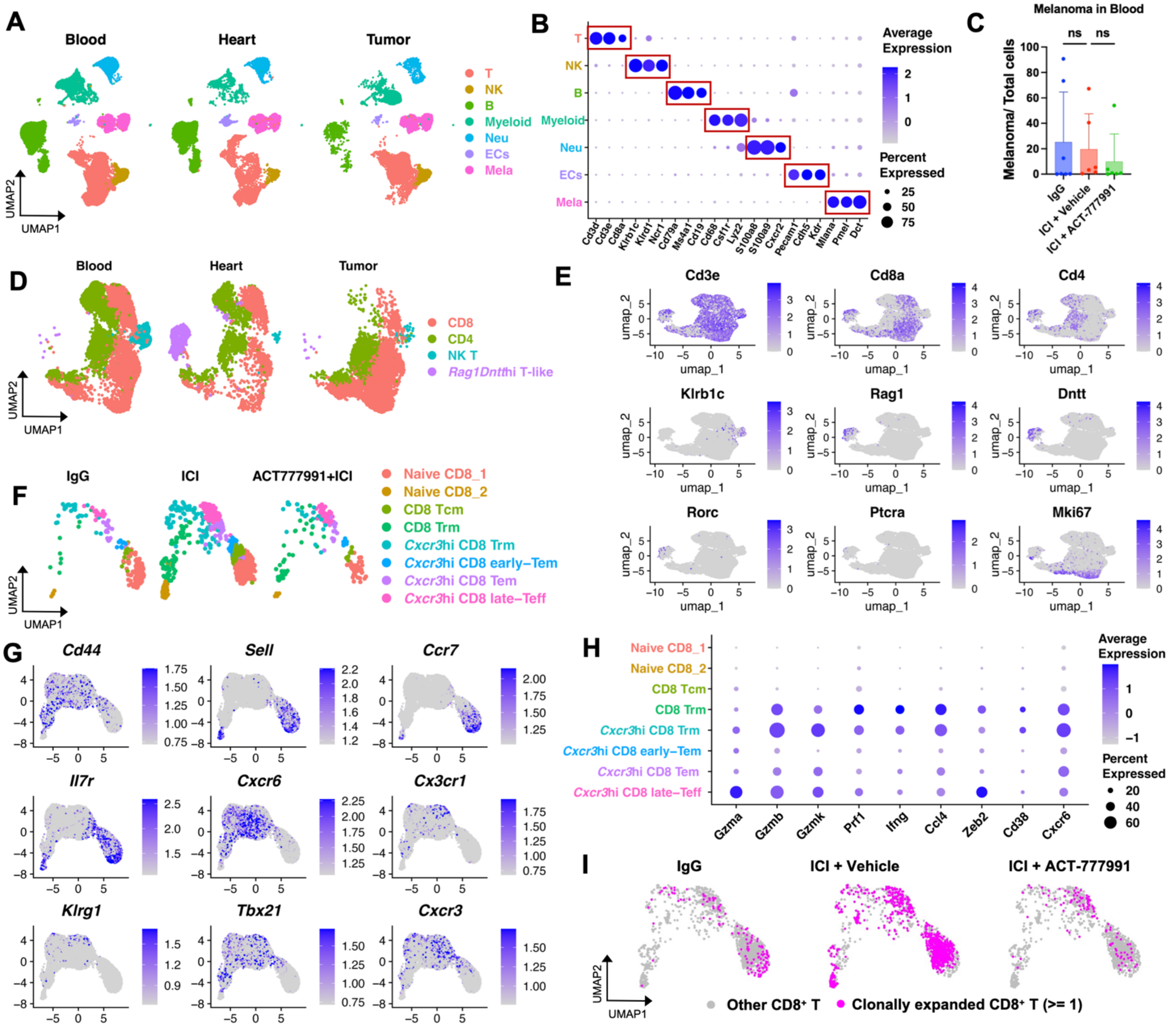


**Fig. S4**. **Single-cell characterization and annotation of cell populations and $CD8^+$ T cell states across blood, heart, and tumor tissues.** (**A**) UMAP visualization of major cell populations in blood, heart, and tumor tissues. (**B**) Dot plot showing expression of canonical marker genes used to annotate the major cell populations. Dot size indicates the percentage of cells expressing each gene, and color indicates average expression. (**C**) Relative abundance of melanoma cells in blood across the indicated treatment groups. (**D**) UMAP visualization of T-cell populations across blood, heart, and tumor tissues. (**E**) Feature plots showing expression of representative lineage markers used for T cells annotation. (**F**) UMAP visualization of cardiac $CD8^+$ T cell states in IgG, ICI + Vehicle, and ICI + ACT-777991 groups. (**G**) Feature plots showing expression of representative genes used to characterize $CD8^+$ T-cell states in blood, heart, and tumor tissues. (**H**) Dot plot showing expression of representative marker genes across the indicated $CD8^+$ T cell states. Dot size indicates the percentage of cells expressing each gene, and color indicates average expression.

(**I**) UMAP visualization of clonally expanded cardiac $CD8^+$ T cells (clone size $\geq 1$) across the indicated treatment groups.

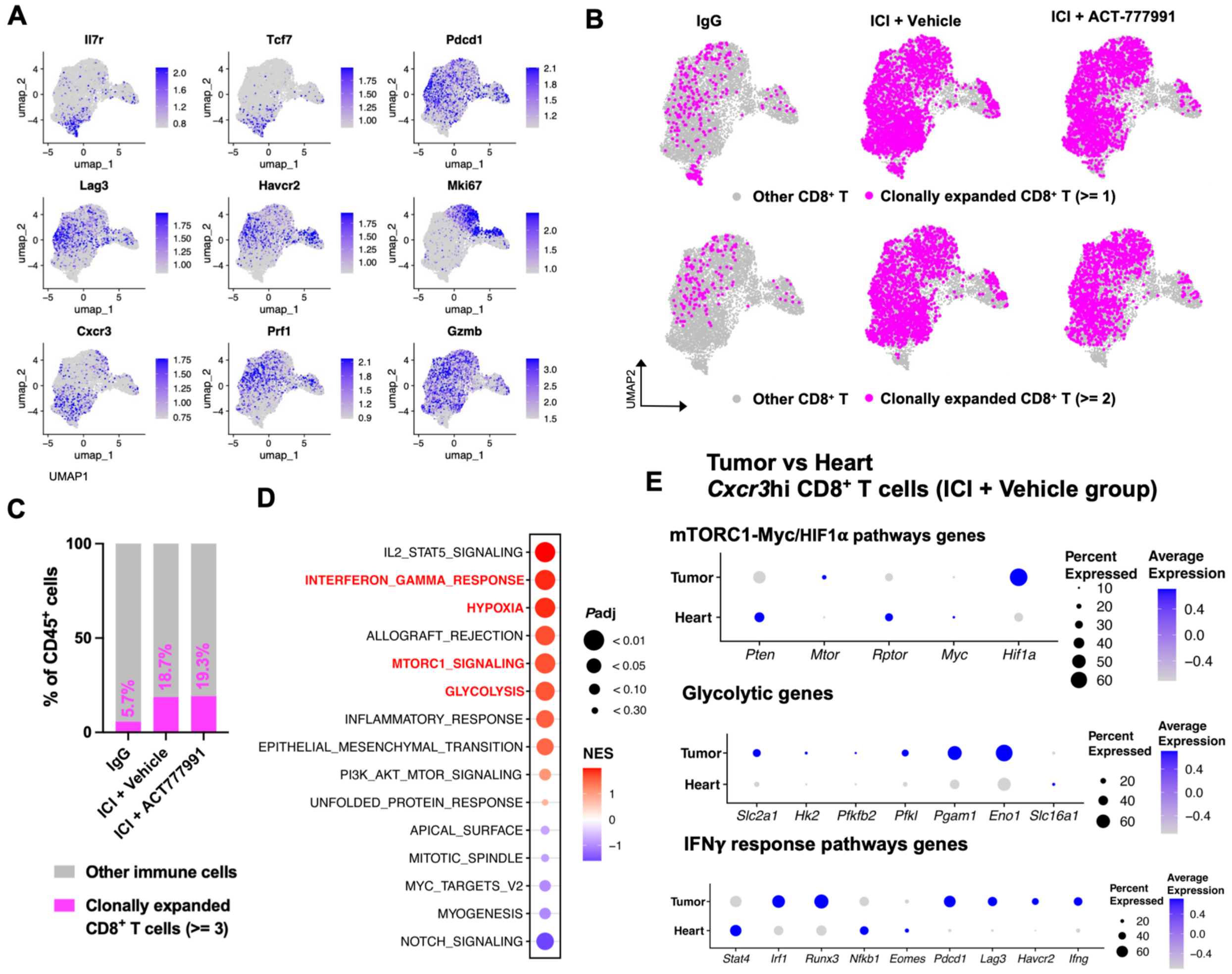


**Fig. S5**. **Clonal expansion and transcriptional differences of $CD8^+$ T cells across heart and tumor tissues.** (**A**) Feature plots showing expression of representative tumor $CD8^+$ T-cell state and functional markers, including *Il7r*, *Tcf7*, *Pdcd1*, *Lag3*, *Havcr2*, Mki67, *Cxcr3*, *Prf1*, and *Gzmb*. (**B**) UMAP visualization of clonally expanded $CD8^+$ T cells in the tumor across IgG, ICI + vehicle, and ICI + ACT-777991 groups. Clonally expanded cells are highlighted using clone-size thresholds of $\geq 1$ (top) and $\geq 2$ (bottom). (**C**) Relative abundance of clonally expanded $CD8^+$ T cells (clone size $\geq 3$) among tumor $CD45^+$ cells across treatment groups. (**D**) Gene set enrichment analysis of tumor- versus heart-derived *Cxcr3*hi $CD8^+$ T cells. Dot size represents adjusted *P* value, and color indicates normalized enrichment score (NES). (**E**) Dot plots comparing expression of mTORC1-Myc/HIF1α pathway genes, glycolytic genes, and IFNγ-response pathway genes between tumor- and heart-derived *Cxcr3*hi $CD8^+$ T cells from the ICI + vehicle group. Dot size represents the percentage of cells expressing each gene, and color indicates average expression.

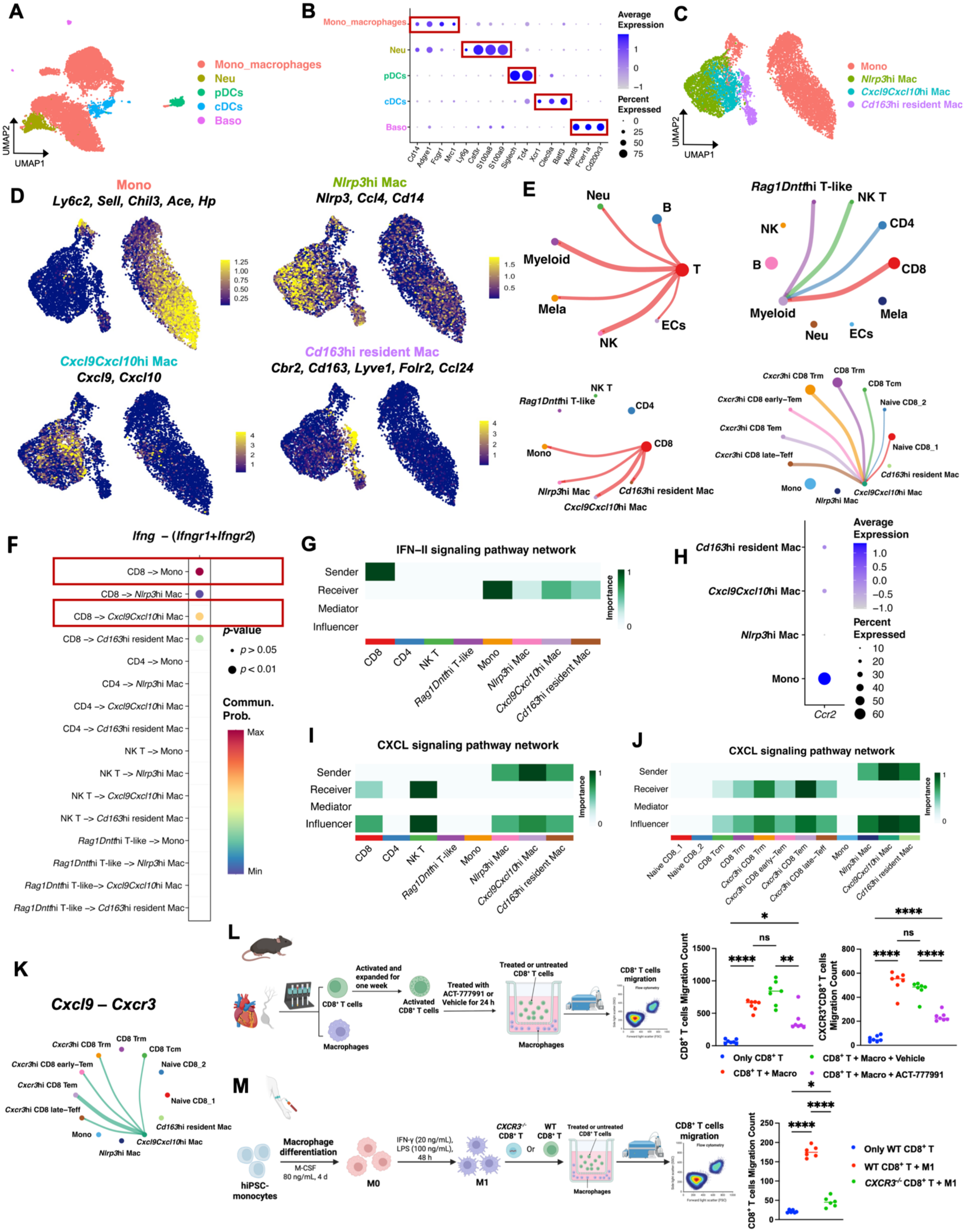


**Fig. S6. Single-cell characterization and cell-cell communication analysis identifies macrophage-$CD8^+$ T cell signaling networks.** (**A**) UMAP visualization of myeloid cell populations, including monocytes, neutrophils, pDCs, cDCs, basophils, and macrophage subsets.

(**B**) Dot plot showing expression of representative marker genes used for annotation of myeloid cell populations. Dot size represents the percentage of cells expressing each gene, and color indicates average expression. (**C**) UMAP visualization of monocyte and macrophage subsets, including monocytes, *Nlrp3*hi macrophages, *Cxcl9Cxcl10*hi macrophages, and *Cd163*hi resident macrophages. (**D**) Feature plots showing expression of representative marker genes used to define monocyte and macrophage subsets. (**E**) Inferred cell-cell communication networks among major cardiac cell populations (top) and among $CD8^+$ T cell and myeloid/macrophage subsets (bottom). (**F**) CellChat dot plot showing predicted IFNG–IFNGR1/IFNGR2 communication across the indicated sender–receiver cell pairs. Dot size indicates statistical significance, and color represents communication probability. (**G**) IFN-II signaling pathway network showing the inferred sender, receiver, mediator, and influencer roles of T cells and monocytes_macropahges. (**H**) Dot plot showing CCR2 expression across monocyte and macrophage subsets. Dot size represents the percentage of cells expressing each gene, and color indicates average expression. (**I**) CXCL signaling pathway network showing the inferred sender, receiver, mediator, and influencer roles of major cardiac cell populations. (**J**) CXCL signaling pathway network showing the inferred communication roles of $CD8^+$ T cell and monocytes_macrophage. (**K**) Inferred CXCL9-CXCR3 communication network among cardiac $CD8^+$ T cell and myeloid/macrophage subsets. (**L**) Experimental design and quantification of macrophage-directed $CD8^+$ T-cell migration using a Transwell assay. Mouse $CD8^+$ T cells were activated and expanded for 1 week, treated with vehicle or ACT-777991 for 24 h, and then placed in the upper chamber of Transwell inserts, with macrophages in the lower chamber. Migrated total $CD8^+$ T cells and $CXCR3^+CD8^+$ T cells in the lower chamber were quantified by flow cytometry. (**M**) Experimental design and quantification of macrophage-directed migration of human PBMC-derived $CD8^+$ T cells using hiPSC-derived macrophages. hiPSC-derived monocytes were differentiated into M0 macrophages with M-CSF and subsequently polarized toward M1 macrophages with IFNγ and LPS. WT or *CXCR3*-deficient human PBMC-derived $CD8^+$ T cells were placed in the upper chamber, with macrophages in the lower chamber. Migrated $CD8^+$ T cells in the lower chamber were quantified by flow cytometry. Data are presented as mean ± SEM. Statistical significance was determined using Brown-Forsythe and Welch ANOVA followed by Dunnett’s T3 multiple-comparisons test (L and M). ns, not significant; $*P < 0.05$, $**P < 0.01$, $****P < 0.0001$.

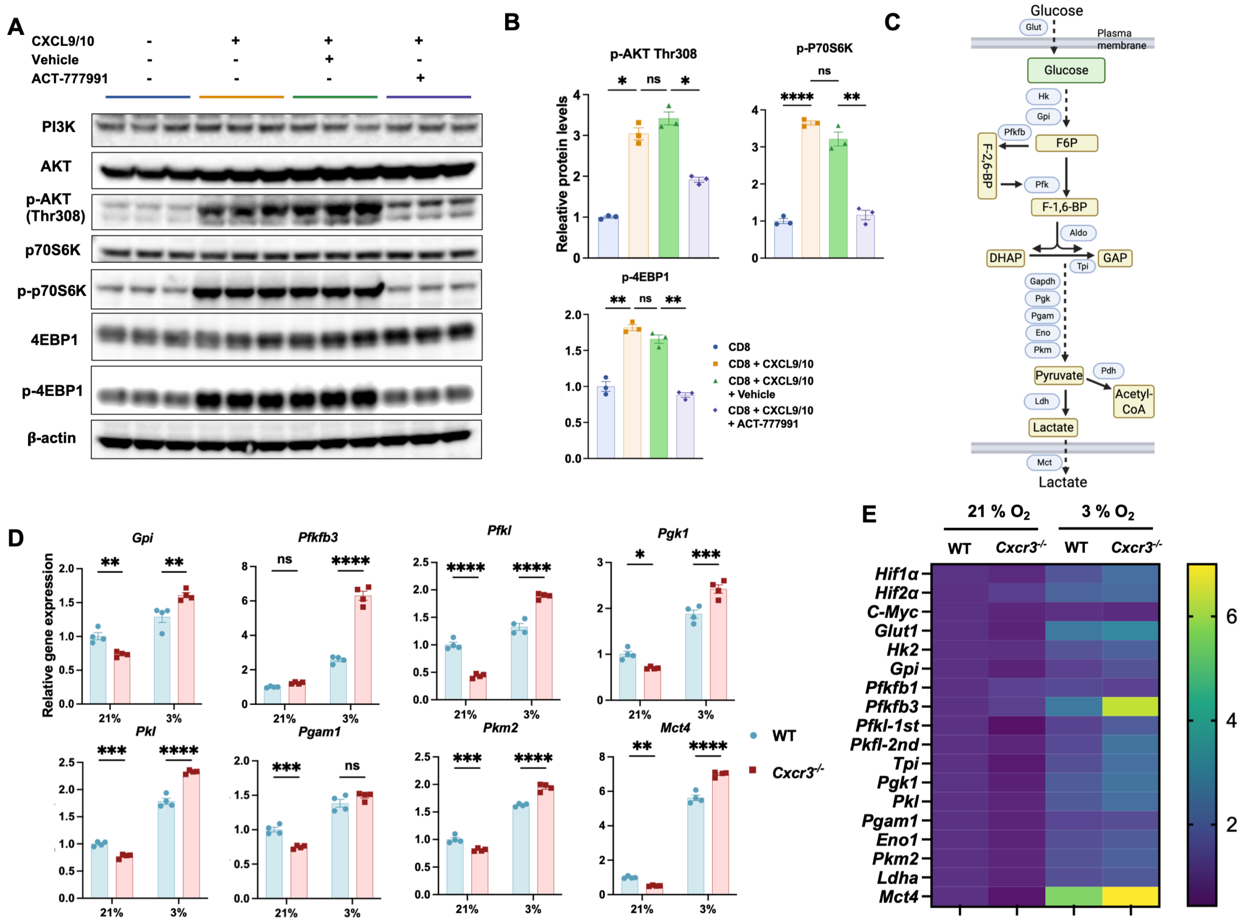


**Fig. S7. CXCR3 regulates mTORC1 signaling and glycolytic programs in $CD8^+$ T cells in an oxygen-dependent manner.** **(A)** Representative immunoblots of PI3K, AKT, phospho-AKT (Thr308), p70S6K, phospho-p70S6K, 4EBP1, and phospho-4EBP1 in $CD8^+$ T cells cultured under 3% $O_2$ and stimulated with CXCL9/10 in the presence of vehicle or ACT-777991. β-actin served as a loading control. (**B**) Quantification of phospho-AKT (Thr308), phospho-p70S6K, and phospho-4EBP1 protein levels from (A). **(C)** Schematic representation of the glycolytic pathway highlighting genes examined in subsequent analyses. **(D)** Relative expression of the glycolysis-associated genes *Gpi*, *Pfkfb3*, *Pfkl*, *Pgk1*, *Pkl*, *Pgam1*, *Pkm2*, and *Mct4* in WT and $Cxcr3^{-/-}$ $CD8^+$ T cells cultured under 21% or 3% $O_2$. (**E**) Heatmap of qPCR-derived relative expression levels of hypoxia- and glycolysis-associated genes in WT and $Cxcr3^{-/-}$ $CD8^+$ T cells cultured under 21% or 3% $O_2$. Data are presented as mean ± SEM. Statistical significance was determined using Brown-Forsythe and Welch ANOVA followed by Dunnett’s T3 multiple-comparisons test (B), two-way ANOVA followed by Šídák’s multiple-comparisons test (D). ns, not significant; *$P < 0.05$, **$P < 0.01$, ***$P < 0.001$, ****$P < 0.0001$.

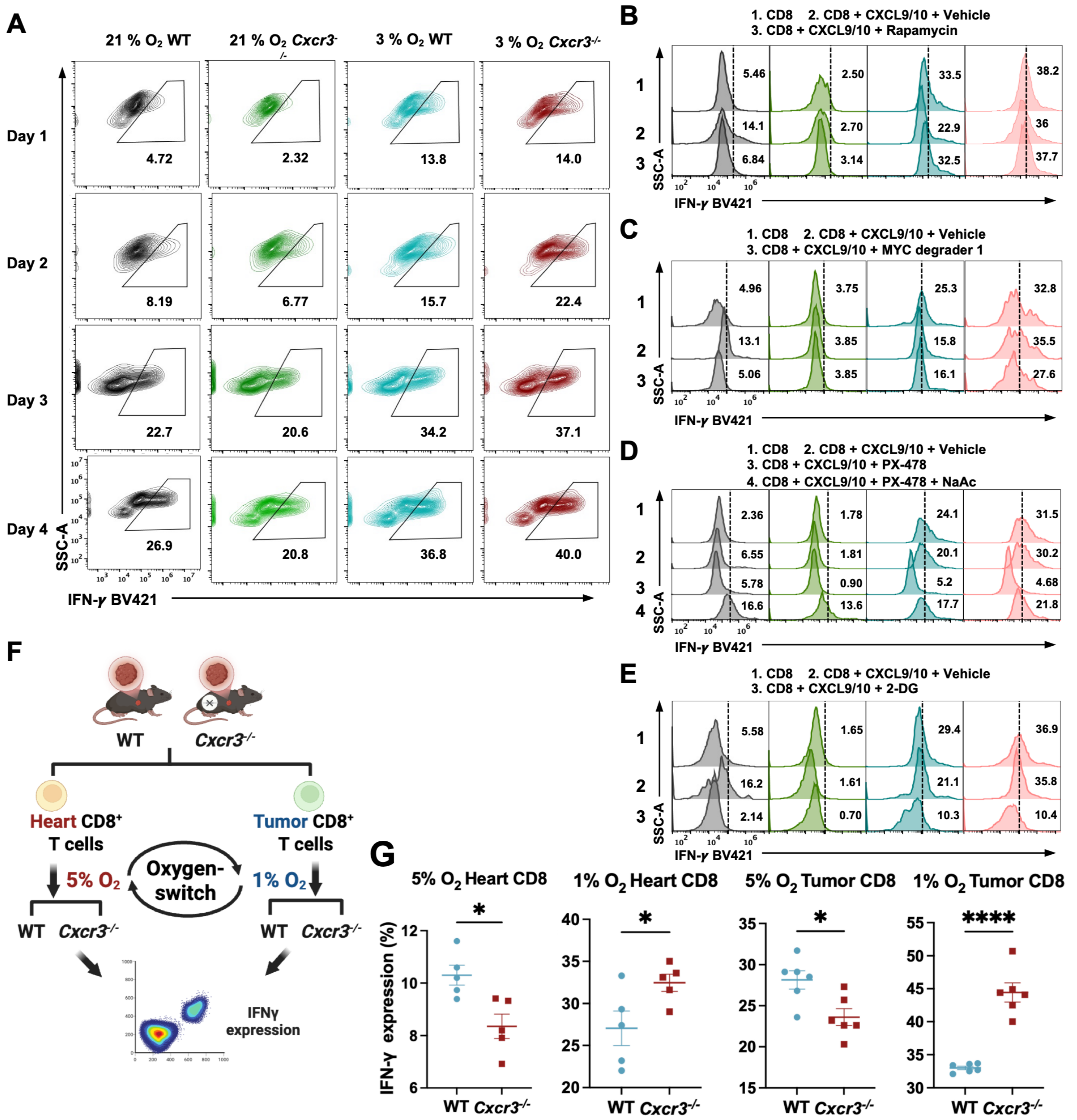



**Fig. S8. Oxygen-dependent regulation of CXCR3-mediated $CD8^+$ T-cell effector function.** (**A**) Representative flow cytometry plots of IFNγ expression in WT and *Cxcr3*$^{-/-}$ $CD8^+$ T cells cultured under 21% or 3% $O_2$ for the indicated times, corresponding to the quantification shown in **Fig. 6A**. Numbers indicate the percentages of $IFN\gamma^+$ cells within the indicated gates. (**B** to **E**) Representative flow cytometry histograms of IFNγ expression corresponding to the experiments quantified in **Fig. 6**, **B** to **E**. WT and *Cxcr3*$^{-/-}$ $CD8^+$ T cells were cultured under 21% or 3% $O_2$ and stimulated with CXCL9/10 in the presence of vehicle, rapamycin (B), MYC degrader 1 (C), PX-478 with or without sodium acetate (NaAc) (D), or 2-deoxy-D-glucose (2-DG) (E), as indicated. Numbers indicate the percentages of $IFN\gamma^+$ cells. (**F**) Experimental design for reciprocal oxygen-switch experiments using WT and *Cxcr3*$^{-/-}$ $CD8^+$ T cells isolated from the hearts or tumors of melanoma-bearing ICIM mice. Cells were expanded *ex vivo*, cultured under 5% or 1% $O_2$, and analyzed for

IFNγ expression by flow cytometry. (**G**) Quantification of IFNγ expression in heart- and tumor-derived WT and *Cxcr3*$^{-/-}$ CD8$^+$ T cells cultured under 5% or 1% $O_2$, as indicated. Data are presented as mean ± SEM. Statistical significance was determined two-tailed unpaired Welch’s t-tests (G). *$P < 0.05$, ****$P < 0.0001$.

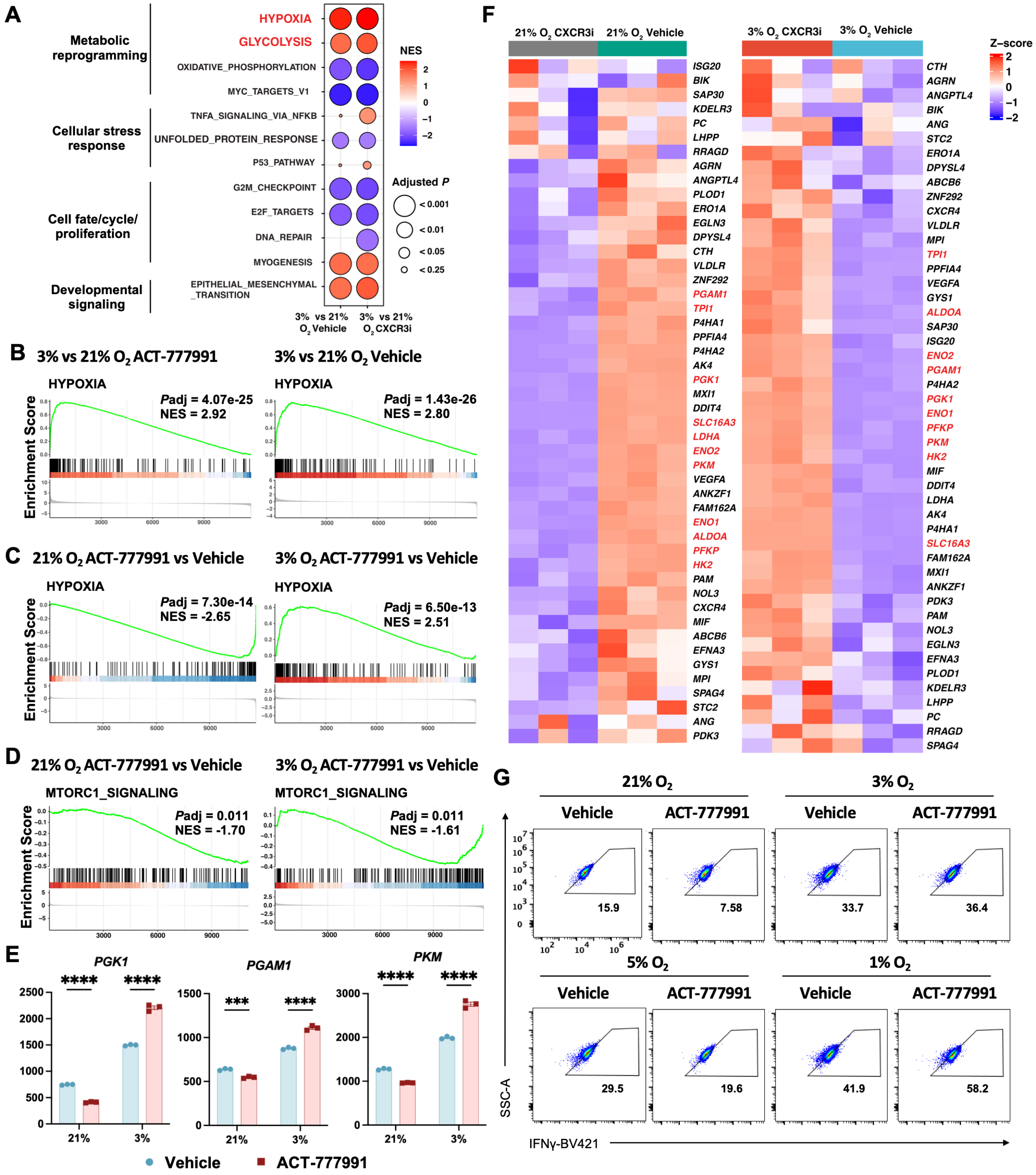


**Fig. S9. Oxygen-dependent transcriptional and functional responses to CXCR3 blockade in human CD8$^+$ T cells.** (**A**) Hallmark pathway enrichment analysis comparing human CD8$^+$ T cells cultured under 3% versus 21% $O_2$ in vehicle- or ACT-777991-treated conditions. Circle size indicates adjusted *P* value, and color indicates normalized enrichment score (NES). (**B**) GSEA of the Hallmark hypoxia pathway comparing 3% versus 21% $O_2$ in ACT-777991- or vehicle-treated $CD8^+$ T cells. (**C** and **D**) GSEA of the Hallmark (C) hypoxia pathway and (D) mTORC1 signaling comparing ACT-777991– and vehicle-treated $CD8^+$ T cells under 21% or 3% $O_2$. (**E**) Expression of representative glycolytic genes in vehicle- and ACT-777991–treated human $CD8^+$ T cells cultured under 21% or 3% $O_2$. Expression values are shown as transcripts per million (TPM), and differential expression analysis was assessed using DESeq2 with Benjamini–Hochberg correction for multiple testing. (**F**) Heatmaps of differentially expressed genes associated with glycolytic/metabolic responses in ACT-777991- and vehicle-treated human $CD8^+$ T cells cultured under 21% or 3% $O_2$. Values are row-scaled Z scores. (**G**) Representative flow cytometry plots of IFNγ expression in human PBMC-derived $CD8^+$ T cells cultured under 21%, 3%, 5%, or 1% $O_2$ in the presence of vehicle or ACT-777991, corresponding to the quantification shown in **Fig. 6O**. Numbers indicate the percentages of cells within the indicated gates.
